# Expanded Inhibitory Signaling Shapes Neuronal Activity in a Human Cortical Organoid Model of Down Syndrome

**DOI:** 10.64898/2026.12.09.772670

**Authors:** Elizabeth K. Kharitonova, Marie Shi, Pierre O. Boucher, Jimmy Zheng, Jacob Labovitz, Musarat Khan, Samuel Essig, Sara Grubbs, Clara Chung, Michelle J. Kim, Maya P. Weidman, Natalie B. Campbell, Martin Thunemann, Maria Medalla, Chandramouli Chandrasekaran, Christopher V. Gabel, Ella Zeldich

## Abstract

Down syndrome (DS), caused by trisomy of chromosome 21, is the most common genetic cause of intellectual disability. Trisomy 21 has been shown to alter the timing of neurogenesis and increases the proportion of inhibitory neurons (InNs), however, how these compositional changes affect the function of developing neuronal networks remains unclear. Here, we used dorsal cortical organoids (COs) derived from three isogenic pairs of euploid and trisomic cell lines. In our multi-modal approach, we found that trisomic COs reproduced the compositional and transcriptional changes of the fetal DS cortex and showed upregulated synapse assembly and GABAergic signaling programs. Functionally, trisomic neurons participated in more synchronous networks, but their activity was temporally restricted. Pharmacological probing of the GABA-A pathway was consistent with elevated inhibitory tone in trisomic neuronal networks. Together, these findings identify altered inhibitory signaling as an early feature of the developing trisomic cortex that shapes network activity.

## Introduction

Down syndrome (DS), caused by triplication of the 21^st^ chromosome (HSA21), is the most common genetic cause of intellectual disability (ID)(*1*–*3*). Triplication of HSA21 genes results in a widespread gene dosage imbalance that disrupts developmental programs across multiple cell lineages and leaves the developing nervous system particularly vulnerable(*4*, *5*). Consequently, abnormalities that arise early in fetal development establish a foundation for the neuropathology and the associated cognitive impairment observed postnatally.

Normal cortical development relies on coordinated programs of progenitor proliferation, lineage commitment, neuronal differentiation, migration, and synaptic maturation. Recent studies of human fetal tissue indicate that these processes are disrupted in DS. In support of this, transcriptomic analyses of human fetal cortical tissue have identified widespread transcriptional dysregulation affecting neurogenesis, neuronal maturation, and synaptic development (*4*–*6*). Recent lineage-tracing studies have demonstrated trisomy 21-related cell-type specific vulnerabilities; trisomy 21 promoted premature radial glial cell (RGC) lineage progression and inhibitory neuron (InN) differentiation at the expense of excitatory neuron production (*7*). Further, cell composition analysis of prenatal neocortical tissue also showed an increased proportion of InNs in trisomy at early and mid-gestational timepoints (*6*). Together, these studies suggest that trisomy 21 disrupts developmental programs during corticogenesis, altering neuronal timing and specification, and in turn, cortical composition (*5*–*7*).

It is still unclear, however, how this altered neuronal allocation, and specifically the overrepresentation of InNs, contribute to functional abnormalities, affecting neuronal excitability, synchrony, and connectivity (*8*). Functional evidence comes largely from mouse models. The Ts65Dn mouse model has reliably demonstrated enhanced GABAergic inhibition (*9*) as well as impaired long-term potentiation, reduced neuronal excitability, and deficits in learning and memory (*10*). Pharmacological reduction of inhibitory signaling partially restores synaptic plasticity and cognitive performance (*9*, *10*). While mouse models have helped to provide mechanistic insight, many are incomplete in their representation of HSA21 homologues and exhibit phenotypic drift (*2*, *11*). Even humanized DS mouse models like TcMAC21 fail to fully recapitulate the full spectrum of neuronal DS phenotypes (*12*, *13*). Consequently, it remains unclear whether abnormalities in neuronal circuit assembly and alterations in inhibitory signaling are conserved in the developing human nervous system, and how they may relate to the heterochronic developmental trajectories identified in the recent human transcriptomic findings.

To address these gaps, we use iPSC-derived cortical organoids (COs), which recapitulate key molecular, cellular, electrophysiological and transcriptional features of the mid-gestational human cortex (*14*, *15*). Previous work in two-dimensional (2D) DS patient-derived induced pluripotent stem cell (iPSC) models demonstrated altered progenitor proliferation, delayed neuronal maturation, impaired dendritic arborization, and disrupted synapse formation when compared to euploid controls (*16*, *17*). However, these models lack the three-dimensional spatial organization, heterogeneous cell composition, and intercellular communication necessary for circuit formation and network activity. COs preserve these features, and transcriptomically and electrophysiologically resemble the fetal mid-gestational period (*18*–*23*). This developmental timepoint mirrors the window during which altered neuronal composition, including the overrepresentation of InNs, arises in fetal DS tissue (*6*). COs thus provide a physiological platform to contextualize trisomy-driven functional changes and their relationship to neuronal specification, cell migration, synaptogenesis, and the assembly of neuronal networks (*14*, *15*).

Our previous studies have demonstrated that trisomic COs faithfully recapitulate trisomic neurodevelopmental features including impaired neurogenesis, reduced CO size, and altered neuronal developmental trajectory (*24*, *25*). Here, we use dorsal COs, which imitate aspects of the developing dorsal forebrain and give rise predominantly to excitatory glutamatergic neurons, glia, neural progenitors, and a smaller population of physiologically relevant inhibitory neuron populations (*18*, *26*, *27*). By combining transcriptomic analyses, live-cell calcium imaging, multielectrode array (MEA) recordings, and immunohistochemistry, we uncover how developmental alterations in neuronal composition and maturation influence excitatory neuron function and network dynamics in DS. This multimodal approach enables us to define how developmental changes in inhibitory neuron abundance and inhibitory signaling contribute to neuronal network dysfunction in the developing trisomic cortex.

## Results

### Cortical organoids (COs) recapitulate human fetal cell composition and trisomy 21-related transcriptional changes

COs were generated from three isogenic pairs of human iPSC lines, each consisting of a trisomy 21 line and its euploid control **(Fig. 1A).** COs from the female WC-24-02-DS B/M (*25*, *28*) and male DS1-iPS4-disomic/trisomic (*29*), hereafter referred to as WC and DS1, respectively, were cultured for 120 days in vitro (DIV) and used for single-cell RNA sequencing (scRNA-seq). An additional previously profiled female line (*28*), iLD11#3/iLD11(2)-1 (hereafter referred as ILD), was used for histological assessment.

**Figure 1.**
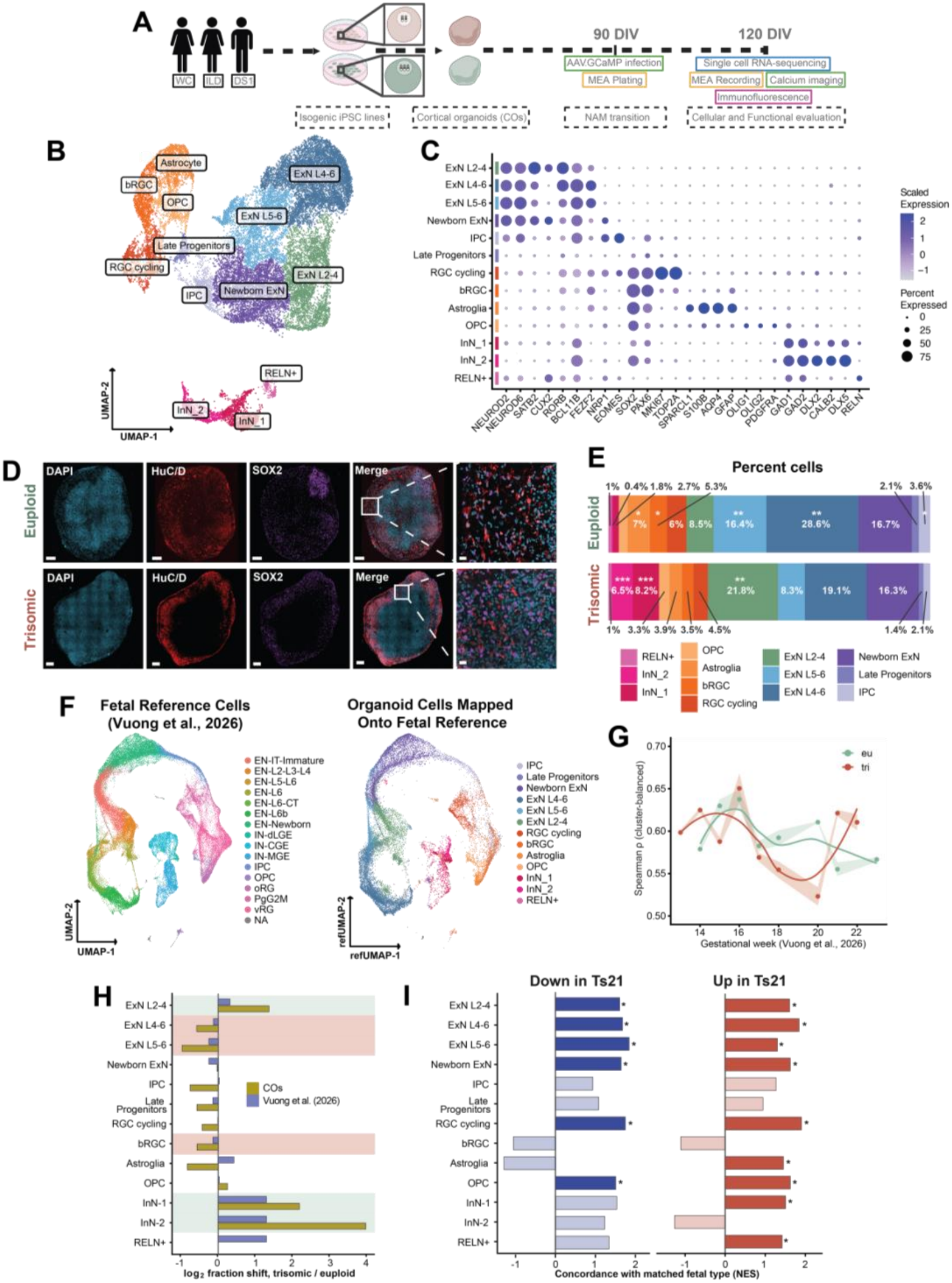
Trisomic COs show transcriptional concordance with the fetal Down syndrome cortex and altered neuronal composition. **(A)** Schematic of the experimental design Created in BioRender. Kharitonova, E. (2027) https://BioRender.com/r2upop1. **(B)** Uniform manifold approximation and projection (UMAP) embedding of 26251 single cells from euploid and trisomic COs, colored by annotated cluster identity: Radial Glial Cells (RGCs) include bRGC (basal RGC) and RGC cycling, dark orange; glia include Astroglia, oligodendrocyte precursor cells (OPC), light orange; intermediate progenitor cells (IPC), light purple; late progenitors, purple; newborn excitatory neurons (ExNs) (Newborn ExN), dark purple; superficial layer ExNs (ExN) (ExN L2-4), green; deep layer ExNs (ExN L4-6, ExN L5-6), blue; inhibitory neurons (InN) (InN_1, InN_2, RELN+), pink. **(C)** Canonical markers for each major cell type. Dot size denotes the percentage of cells in a cluster expressing each gene, and color denotes scaled mean expression. **(D)** Representative immunofluorescence images of euploid and trisomic COs at 120 DIV, stained for HuC/D (neurons) and SOX2 (progenitors) and co-stained with DAPI. Insets show magnified regions. Scale bars: 100 µm (20 µm magnified inset). **(E)** Proportion of cells in each cluster in euploid and trisomic COs based on the scRNA-seq data. Asterisks denote clusters with a significant difference in abundance between genotypes (sccomp; *[p/FDR < 0.05], **[< 0.01], ***[< 0.001]). **(F)** Left, UMAP of the fetal cortex reference from Vuong et al. (2026), colored by reference cell type. Right, CO cells mapped onto the fetal reference UMAP, colored by CO cluster identity. **(G)** Developmental staging of COs. Spearman correlation (ρ) between matched CO and fetal cell types at each gestational week, averaged across cell types. Lines show loess fits; shaded areas show ± SEM (n = 2 pooled samples per genotype). **(H)** Log2 fold change in the fraction of each cell type in trisomic relative to euploid samples, in COs (gold) and the fetal cortex (Vuong et al., 2026; purple). Green shading, cell types significantly expanded in euploid COs and fetal cortices; red shading, cell types significantly expanded in trisomic samples. **(I)** Concordance between fetal and CO trisomy-associated differential expression. Genes downregulated (left) or upregulated (right) in each trisomic fetal cell type were tested for enrichment (NES) in the matched CO cell type. Chromosome 21 genes were excluded. *padj <0.05; faded bars, ns, not significant.

Across COs derived from two isogenic paired lines, we retained 26,251 high-quality cells (**Fig. S1A, B).** Unsupervised clustering resolved 21 transcriptionally distinct populations (**Fig. S2A** and **Supplemental Table 1)**, 12 of which expressed canonical excitatory neuron (ExN) markers and 3 expressed inhibitory neuron (InN) markers/*RELN*. Based on differentially expressed genes between clusters **(Fig. S2B)** and canonical markers **(Fig. S2C),** these 12 ExN clusters were combined into four ExN populations: Newborn ExNs, superficial-layer ExNs (ExN L2-4), deep-layer ExNs containing layer 4 neurons (ExN L4-6), and deep-layer ExNs (ExN L5-6). InN clusters expressed pan-interneuron markers but showed little to no expression of ventral progenitor or MGE-derived markers (e.g. *NKX2-1*, *LHX6*, *SST*; **Fig S3A**), which suggests that they are dorsally, rather than ventrally derived. InN_1 and InN_2 were kept separate due to their distinct transcriptomic profiles **(Fig. S3A-E).** InN_2 was enriched for *SCGN+/GAD2+* cells, consistent with locally born dorsal InNs (**Fig. S3B, C**), with *DLX2*+/SCGN+ co-labeled InNs detected in both genorypes (**Fig. S3F**). InN_1 was enriched for PBX3+/TSHZ1+/ERBB4+ cells, consistent with migrating, olfactory bulb-like InNs (**Fig. S3D, E**). Together, these profiles match two dorsally derived interneuron populations (*7*, *30*).

This resulted in 13 final major cell types distributed between 21 distinct clusters (**Fig. 1B**), which were annotated using canonical markers, revealing progenitors, ExN and InN subtypes, and glial populations reflective of the developing dorsal cortex **(Fig. 1C, Supplemental Table 1**). Immunostaining confirmed broad population identity, with SOX2+ progenitors and HuC/D+ neurons present in both euploid and trisomic COs (**Fig. 1D**).

As expected, HSA21 genes showed an overall increase in trisomic COs across populations (**Fig. S4A, B**). All samples, from both sexes and genotypes contributed to all major cell populations (**Fig. S4C-H**). While both euploid and trisomic COs contained all cell types, the proportions of these cell types differed between genotypes. Trisomic COs had significantly more inhibitory neurons (InN_1 and InN_2), superficial-layer excitatory neurons (ExN L2-4) and fewer deep-layer excitatory neurons (ExN L4-6 and L5-6) and basal Radial Glia Cells (bRGCs) (**Fig. 1E, Supplemental Table 2)**, consistent with the altered neuronal subtypes reported in trisomy 21 (*6*, *25*). Immunostaining confirmed the shift in superficial-layer neurons (**Fig. S5A**): the proportion of NeuN+ neurons, normalized to DAPI, was unchanged between genotypes (19% euploid vs. 18% trisomic; p = 0.6919, Linear mixed model (LMM); **Fig. S5B**), whereas SATB2+ superficial-layer neurons were significantly increased in trisomic COs (4% euploid vs. 12% trisomic, p = 0.0174, LMM; **Fig. S5B).** CTIP2+ neuron quantification, however, did not differ between genotypes (50% euploid vs. 44% trisomic, p = 0.2757, LMM; **Fig. S5B**). This and subsequent immunostaining statistical details evaluating cell line and differentiation-specific effects are summarized in **Supplemental Table 2.**

To evaluate how closely our COs resemble the developing human cortex, we mapped CO cells onto a human DS fetal cortex reference dataset containing both trisomic and euploid samples (*6*). CO populations projected onto their expected native fetal cortex counterparts (**Fig. 1F, Supplemental Table 3)**. Gene expression correlation between CO and fetal cell types confirmed correspondence at the level of broad cell classes: ExNs, InNs, RGCs and progenitors, astroglia, or oligodendrocyte precursor cells (OPCs) (**Fig. S6A).** To assess the developmental correspondence between our COs at 120 DIV and the human fetal cortex, we correlated each CO population with its matched fetal cell type at each reported gestational week (GW) and averaged across populations. Correspondence peaked at GW 14-16 for euploid COs. In contrast trisomic COs correlated broadly across GW 13-22 without a clear peak (**Fig. 1G**), which may result from averaging the signal across multiple cell types. To examine this further, we identified the highest correlated GW (labeled inferred age) for each cell type separately. Trisomic cells had an older inferred age in 10 of 13 cell types. The difference between genotypes varied by cell type, with the largest differences in Astroglia, superficial ExNs (ExN L2-4), and inhibitory neurons (InN_1) (**Fig. S6B, Supplemental Table 3**).

Next, we analyzed whether trisomy-associated changes captured in COs reflect those observed in the developing human cortex. The direction of trisomic versus euploid changes in cell-type proportions (log2 fold change, trisomic/euploid) was largely concordant between each CO population and its matched fetal cell type, defined as the fetal cell type to which most of its cells mapped **(Supplemental Table 3).** Six CO populations with significantly altered proportions shifted in the same direction as their fetal counterparts, including the expansion of InN-1, InN-2, and ExN L2-4 and the reduced representation of the ExN L4-6, ExN L5-6, and bRGC populations (**Fig. 1H**). Notably, five out of six of these key dysregulated populations were neurons, suggesting our COs faithfully capture the dysregulated neuronal compositional abnormalities in DS.

Finally, we asked whether trisomy-associated gene expression changes were also shared between fetal and CO cells. We identified up- and downregulated genes in each trisomic fetal cell type, excluding chromosome 21 genes so that the comparison was not skewed by gene dosage effect (**Supplemental Table 4)**. These fetal gene sets were then tested by gene set enrichment analysis (GSEA) against all genes in the matched CO population, ranked by change in trisomic versus euploid expression (**Supplemental Table 3)**. While IPC, late progenitor, bRGC and InN_2 populations showed no significant concordance **(Fig. 1I),** fetal trisomy-associated changes were reproduced in all four excitatory neuron populations, RGC cycling, and OPC populations, in both directions **(Fig. 1I).** Concordance was widespread for upregulated genes, with 9 of 13 CO populations significantly enriched for fetal trisomy-upregulated genes, compared with 6 of 13 for downregulated genes. Together, these findings indicate that trisomic COs capture both the shifts in neuronal composition and the downstream transcriptional changes of trisomic neurons in the fetal cortex.

### Trisomic CO neurons have greater capacity for synapse assembly

Next, we examined genotype-driven change in gene expression within each neuronal population. Differential expression analysis **(Supplemental Table 5)** revealed the largest number of differentially expressed genes (DEGs; FDR < 0.05) in ExN L2-4 and InN_1 (745 and 829, respectively) (**Fig. 2A**), two populations significantly overexpanded in both our COs and fetal data. In contrast, ExN L4-6 and ExN L5-6, the two neuronal populations with reduced representation in both our COs and fetal data, had the fewest DEGs (84 and 21, respectively) (**Fig. 2A**). InN_2 was excluded from the analysis because it contained too few euploid cells (14 in DS1 and 42 in WC) for reliable differential expression, and no DEGs reached FDR < 0.05 (minimum FDR = 0.30).

**Figure 2.**
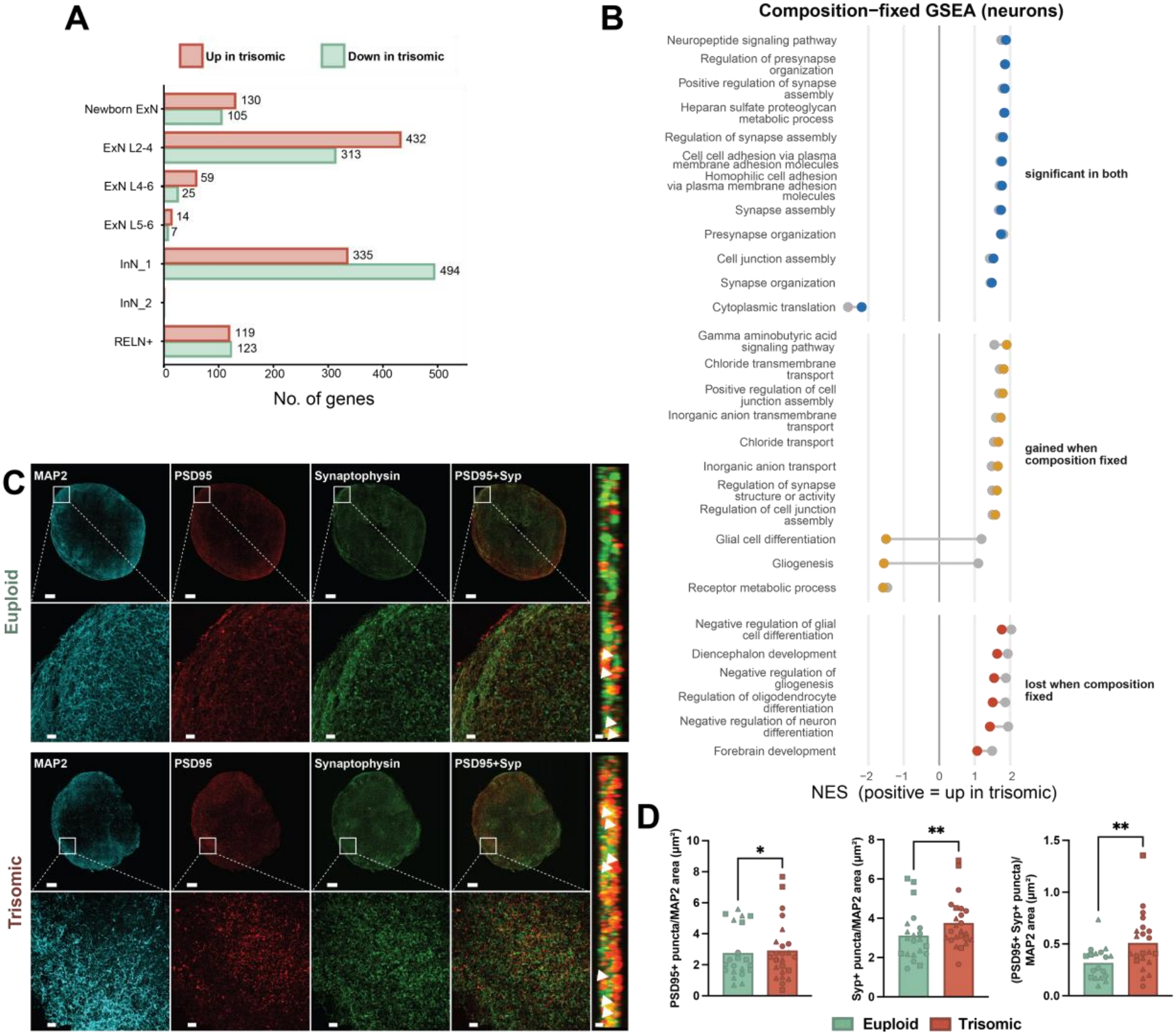
Trisomic neurons upregulate synaptic programs independent of subtype composition and show increased synaptogenesis. (**A**) Number of differentially expressed genes (DEGs; FDR < 0.05) in each neuronal population. Red, upregulated in trisomic COs; green, down in trisomic COs. (**B**) Gene set enrichment analysis (GSEA) of GO Biological Process terms across all CO neurons. Gray points show normalized enrichment scores (NES) at the original subtype composition; colored points show NES with neuronal subtype composition held constant between genotypes. Terms are grouped as significant in both analyses (blue), significant only when composition was fixed (gold), or significant only at the original composition (red) (FDR < 0.05). Positive NES, enriched in trisomic neurons; negative NES, enriched in euploid neurons. (**C**) Representative immunofluorescence images of euploid (top) and trisomic (bottom) COs at 120 DIV, stained for MAP2 (dendrites), PSD95 (postsynaptic) and synaptophysin (Syp; presynaptic). Lower panels show magnified regions. Right, cross-sectional view; arrowheads indicate colocalized PSD95+/Syp+ puncta. Scale bars: 100 µm whole CO, 20 µm magnified CO, 2 µm cross-sectional view. (**D**) Density of PSD95+ (left) (LMM, difference = 0.746, (95% CI 0.082-1.41); p = 0.0286), Syp+ (middle) (LMM, difference = 0.670, (95% CI 0.234 – 1.16); p = 0.0043) and colocalized PSD95+/Syp+ (right) puncta per µm² of MAP2+ area (LMM, difference = 0.248, (95% CI 0.092 – 0.408); p = 0.0028). Immunostaining data are from three cell lines: WC (3 differentiations), ILD (2 differentiations) and DS1 (3 differentiations). LMM model included genotype as a fixed effect, and differentiation nested within cell line as random effects. Each point represents one CO (n = 21 euploid, n = 24 trisomic, 3 cell lines); shapes denote cell lines. Bars show mean ± SEM; *p<0.05, **p<0.01. Cell line and differentiation effects and full model output are in **Supplemental Table 2.**

Inspection of the DEGs across neuronal subtypes revealed that trisomy-upregulated genes consistently included synaptic adhesion molecules and neurotransmitter receptor subunits (*LRRTM2, LRRTM3, SLITRK3, FLRT3, LRFN5, CBLN2, NRXN1, GABRA1, GABRG1, GRIA1, GRIA2,* **Fig. S7A-F, Supplemental Table 6**). Consistent with this, Gene Ontology (GO) analysis of trisomy-upregulated genes for ExN and InN subtypes was enriched for synapse organization, cell-cell adhesion via plasma membrane adhesion molecules, postsynaptic specialization and density membrane, synaptic vesicle transmission, and glutamatergic and GABAergic synapse terms (**Fig. S7A, Supplemental Table 6**). Among the top 20 terms enriched in trisomy-upregulated genes, InN_1 and ExN L2-4, two populations overrepresented in trisomic COs (**Fig 1E**), showed the most terms involving synapse structure and assembly, GABAergic and glutamatergic signaling, and synaptic transmission (11 and 8 GO terms, respectively, **Fig. S7B, E**), whereas the underrepresented ExN L4-6 and L5-6 had none (**Fig. S7C, D**).

This enrichment of synaptic pathways, however, may reflect neuronal subtype specific differences in cell proportion and composition, rather than a broader increase in synapse-related transcriptional signatures. For example, ExN L2-4 and InN_1 populations had the strongest synaptic GO signatures and were also expanded in trisomic COs, suggesting that synaptic changes across different neuronal subtypes could be driven by the shift in subtype proportions, or by a broader synaptic signature within trisomic neurons. To distinguish these possibilities, we performed gene set enrichment analysis (GSEA) on all CO neurons at their original subtype composition and with subtype composition held constant between genotypes **(Fig. 2B, Supplemental Table 6).** Holding composition constant gives both genotypes equivalent neuronal subtype composition, so any remaining transcriptomic differences must arise from changes in gene expression within neurons rather than from differences in cell number. Synaptic terms, including presynapse organization, synapse assembly, cell-cell adhesion and synapse organization, remained enriched in both analyses (**Fig. 2B)**, suggesting that these programs are upregulated within neurons regardless of subtype composition. In contrast, several general neuronal differentiation terms lost significance once composition was held constant, indicating that they reflected a shift in subtype proportions. GABA signaling, chloride transport and inorganic anion transmembrane transport reached significance only with composition held constant, showing that their upregulation in trisomic neurons is independent of the observed interneuron expansion. Together, these results suggest that trisomy 21 upregulates synapse assembly and adhesion programs within trisomic neurons, beyond the effect of the shift in subtype proportions.

To determine whether these transcriptomic changes were reflected structurally, we immunostained euploid and trisomic COs for the dendritic marker MAP2, the excitatory postsynaptic scaffold protein PSD95 and the presynaptic vesicle protein synaptophysin (Syp) (**Fig. 2C**). Both PSD95+ and Syp+ puncta densities, normalized to MAP2+ area, were significantly increased in trisomic COs (2.96 euploid vs. 3.71 trisomic, p = 0.0286; 3.16 euploid vs. 3.86 trisomic, p = 0.0042, LMM; **Fig. 2D**). PSD95+/Syp+ puncta colocalization, used to mark putative excitatory synapses, was also increased (0.497 euploid vs. 0.747 trisomic, p = 0.0028, LMM; **Fig. 2D**). Thus, trisomic COs have a higher density of pre- and postsynaptic elements and of putative excitatory synapses, consistent with the upregulation of synapse assembly transcriptomic programs in trisomic neurons.

### Trisomic COs display enhanced synchrony and functional connectivity

To evaluate the functional consequences of trisomy 21-related cellular and transcriptomic alterations, we used live-cell calcium imaging to capture individual neuron and population level activity patterns in COs at 120 DIV. Previous CO studies have established that early coordinated network activity emerges around this time point (*20*, *31*, *32*). COs were first transduced with an adeno-associated virus to express the genetically encoded calcium indicator GCaMP8s under a synapsin promoter and transitioned to neuronal activity media (NAM) at 90 DIV (**Fig. 3A**) (*33*). Immunostaining of COs verified that expression of GCAMP8s was colocalized with NeuN+ cells (**Fig. S8A**). Individual neurons showed increases in GCaMP8s fluorescence during spontaneous activity (**Fig. 3B**). Individual somatic regions of interest (ROIs) were segmented independent of activity (**Fig. S8B**), and fluorescence traces were extracted to quantify spontaneous calcium transients (**Fig. 3C**). Representative calcium traces and corresponding activity heatmaps demonstrate spontaneous activity in both euploid and trisomic COs (**Fig. 3C**).

**Figure 3.**
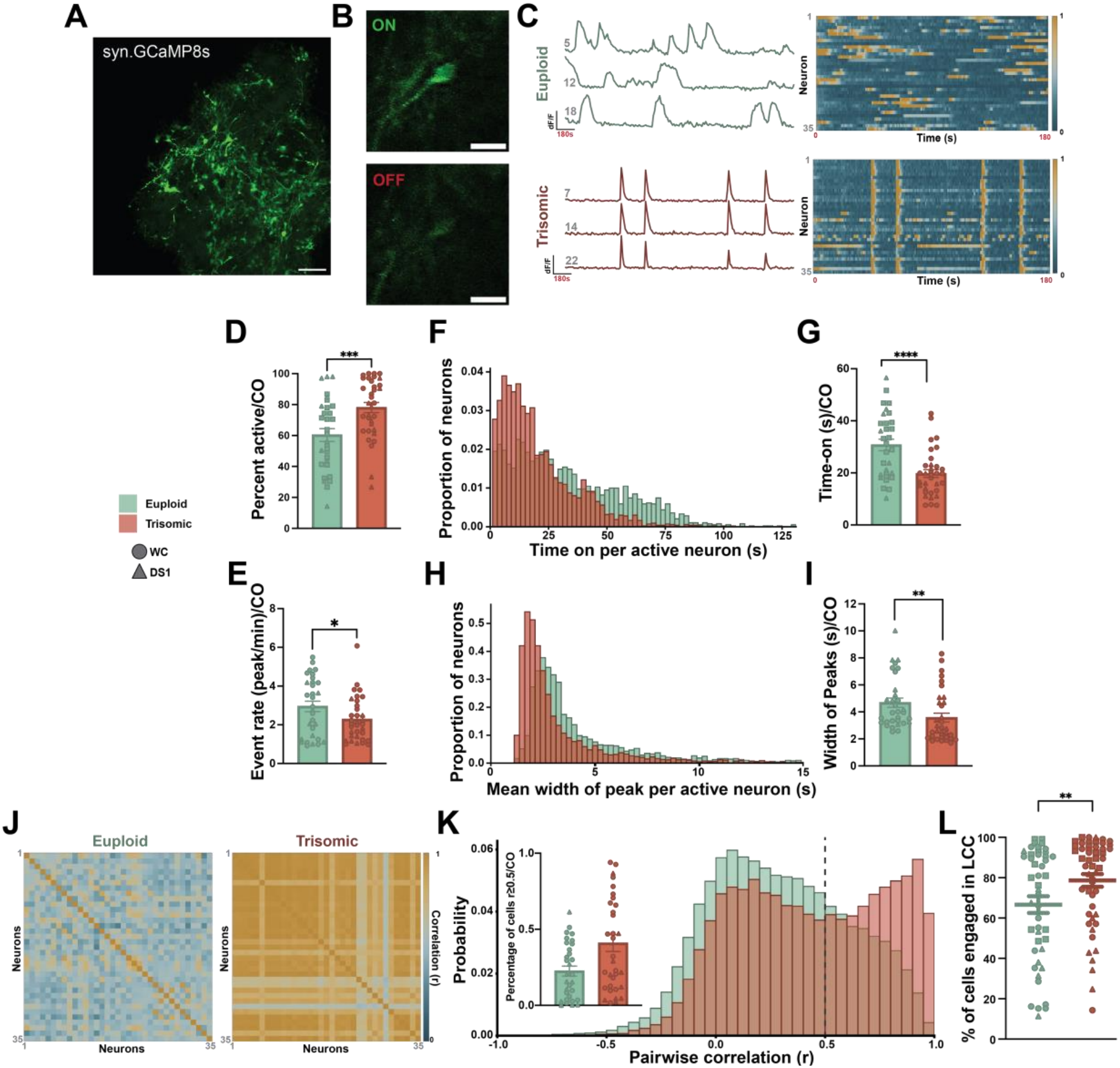
Live-cell calcium imaging suggests altered single-neuron and network activity in trisomy 21. (**A**) Maximum intensity projection of live-cell imaging time-series of GCAMP8s expressing neurons. Scale bar: 50 μm. (**B**) A representative neuronal region of interest (ROI) at a detected peak (ON) and at baseline (OFF). Scale bars: 20 μm. (**C**) Left: representative normalized calcium fluorescence traces on the left from 3 neurons in euploid (top) and trisomic (bottom) COs during spontaneous activity. Right: Heatmaps showing normalized calcium activity for all neurons within a field of view (FOV) over 180s recording. (**D**) Percentage of active neurons (≥1 calcium transient per recording) averaged per CO. LMM, difference = 17.41 (95% CI 7.79 to 27.02); p = 6.16 x 10^-4^. (**E**) Calcium event rate of active neurons per CO (peaks/min). LMM, difference = -0.62 (95% CI -1.24 to -0.01); p = 0.048. (**F**) Overlaid histograms of mean time on per neuron (s). (**G**) Time on per CO (s). LMM on log-transformed per-CO values. Ratio (trisomic/euploid) = 0.68 (95% CI 0.57-0.81); p = 3.62 x 10^-5^. (**H**) Overlaid histograms of mean calcium peak width per neuron (s). (**I**) Calcium peak width per CO (s). LMM on log-transformed per-CO values, ratio = 0.73 (95% CI 0.60-0.89); p = 0.0029. (**J**) Pairwise Pearson correlation matrices from the same euploid and trisomic FOVs shown in (**C**). Warmer colors indicate higher correlation. (**K**) Overlaid histograms of pairwise Pearson correlation coefficients (r) for euploid and trisomic COs. The dashed line marks r = 0.5. *Inset*: percentage of highly correlated neuronal pairs (r ≥ 0.5) per CO. LMM on per-CO percentages. Difference = 16.38 (95% CI 3.50 to 29.26); p = 0.014. (**L**) Proportion of neurons in the largest connected component per CO after thresholding the pairwise correlation matrix at r ≥ 0.5. LMM on per-CO percentages. Difference = 12.88 (95% CI 0.37 to 25.39); p = 0.044. Data are from two cell lines: WC (5 differentiations) and DS1 (3 differentiations). Each point represents one CO, and shapes denote cell line (n = 31 euploid COs, n = 34 trisomic COs). Bars show mean ± SEM of per-CO values. All models included genotype and cell line as fixed effects, and differentiation and FOV as random effects. Fixed effects were tested with F tests with Kenward–Roger degrees of freedom. Estimated marginal means and contrasts were computed with emmeans. ns, not significant; *p < 0.05; **p < 0.01; ***p < 0.001; ****p < 0.0001. Cell line effects and full model output are in **Supplementary Table 2.**

Calcium transients were verified to be spike-dependent with Tetrodotoxin (TTX) treatment. Baseline spontaneous activity was extinguished post-TTX treatment in control COs (p = 0.0171, Paired t test; **Fig. S8C**). To evaluate single-neuron level activity, we first quantified the proportion of neurons exhibiting spontaneous activity. We defined “active neurons” as ones that displayed at least 1 calcium transient during a three-minute time-series. With all neurons pooled, 51.83% of euploid neurons and 64.21% of trisomic neurons were active (**Fig. S8D**). In mixed-effects models, trisomic COs contained a significantly higher proportion of active neurons (58% vs. 76%; p = 6.16 x 10^-4^, LMM; **Fig. 3D**). Statistical details for this and all subsequent calcium imaging analyses, including cell line- and differentiation-specific effects, are summarized in **Supplemental Table 2**. Despite a higher proportion of active neurons, the mean calcium event rate for active neurons was significantly lower in trisomic COs (2.74 vs. 2.11 events/min; p = 0.0481, LMM; **Fig. 3E**).

The duration of spontaneous calcium transients also differed between genotypes. The cumulative time that active neurons spent in an active state (“time on”) was shorter in trisomic neurons (**Fig. 3F**) and was significantly reduced in trisomic COs (25.2 vs. 17.1 s; p = 3.619 x 10^-5^, LMM; **Fig. 3G**). Consistent with this, individual calcium transients were narrower in trisomic neurons (**Fig. 3H**), with a significantly shorter mean peak width per CO (4.54 vs 3.33 s; p = 0.0029, LMM; **Fig. 3I**).

When evaluating network level function, trisomic COs exhibited significantly greater synchronization across the neuronal population. Representative pairwise correlation matrices from euploid and trisomic FOVs illustrated stronger coordinated activity among trisomic neurons (**Fig. 3J**). The distribution of pairwise Pearson correlation coefficients showed a distinct trisomic peak close to r = 1 (**Fig. 3K**). Accordingly, trisomic COs contained a greater proportion of highly correlated neuronal pairs (r ≥ 0.5) than euploid controls (25% vs 41%; p = 0.0136, LMM; **Fig. 3K *inset***), suggesting enhanced functional neuronal coupling.

To determine whether this increased synchrony translated to altered network organization, we performed a network component analysis using thresholded correlation matrices at r ≥ 0.5. A largest connected component (LCC) metric was estimated using a total of 35 neurons per FOV. We found that trisomic COs exhibited a significantly larger LCC, indicating that a greater fraction of neurons participated in a single coordinated functional network (56.7% vs 69.6% of neurons; p = 0.0438, LMM; **Fig. 3L**). These findings indicate that despite reduced individual neuron activity, trisomic neuronal networks are characterized by widespread increased functional synchrony.

### Electrophysiological profiling reveals altered burst dynamics in trisomic COs

To complement our live-cell calcium imaging findings, spontaneous extracellular electrical activity was measured in COs using high density multielectrode array (MEA) recordings. COs were plated on MEA recording chips at 90 DIV and transitioned to NAM, until the start of recording at 125 DIV +/- 10 (**Fig. 4A**). The average firing rate per CO was significantly lower in trisomic COs (4.95 vs. 2.60 spikes/s; p = 0.0018, LMM; **Fig. 4B**).

**Figure 4.**
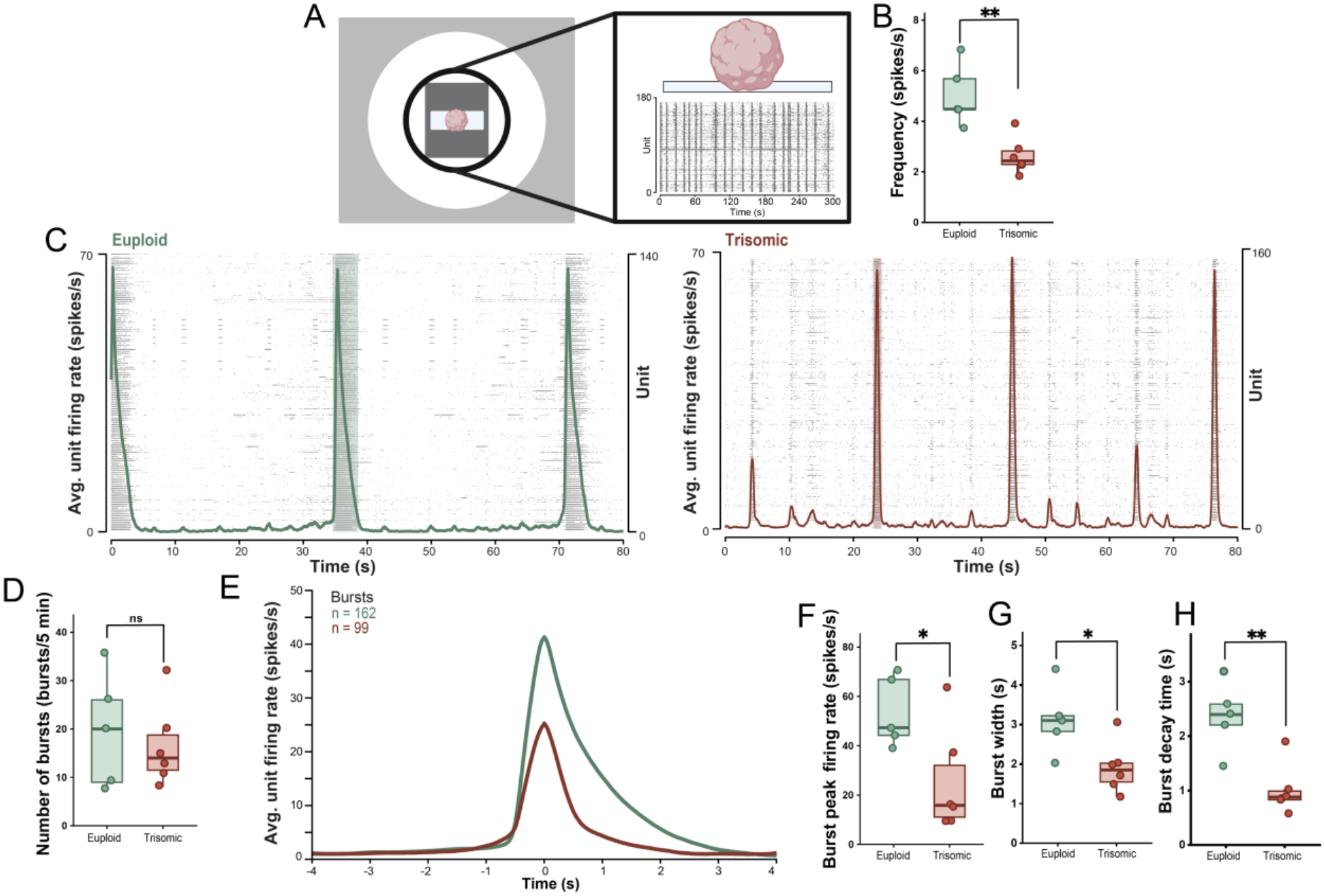
Altered population bursting dynamics in trisomic COs. (**A**) Schematic of the MEA recording configuration and representative population raster plot showing neuronal activity across a 5-minute recording session. Created in BioRender. Kharitonova, E. (2027) https://BioRender.com/084yxqn. (**B**) Average population firing rate per CO (spikes/s). Negative binomial GLMM. Ratio (trisomic/euploid) = 0.53 (95% CI 0.38-0.72); p = 0.0018. (**C**) Representative raster plots and corresponding average unit firing rates from euploid (left) and trisomic (right) COs. Euploid bursts are highlighted in green and trisomic bursts are highlighted in red. (**D**) Number of population bursts per 5 min per CO. Negative binomial GLMM. Ratio = 0.83 (95% CI 0.42-1.65); p = 0.734. (**E**) Average unit firing rate aligned to population burst onset for euploid and trisomic COs. (**F**) Population burst peak firing rate (spikes/s). Log-normal GLMM on per-burst values. Ratio = 0.37 (95% CI 0.18-0.78); p = 0.023. (**G**) Population burst width (s). Log-normal GLMM on per-burst values. Ratio = 0.60 (95% CI 0.41-0.86); p = 0.023. (H) Population burst decay time (s). Ratio = 0.39 (95% CI 0.25-0.60); p = 0.0024. Data are from the WC cell line (n = 5 euploid COs, n = 6 trisomic COs). Each point represents one CO. Euploid CO data is shown in green and trisomic CO data in red. Box plots indicate the median and interquartile range, with whiskers indicating the data distribution. All models included genotype as a fixed effect and CO as random effects. Fixed effects were tested with Wald tests. Ratios are back-transformed estimated marginal means (trisomic/euploid) computed with emmeans. ns, not significant; *p < 0.05; **p < 0.01; ***p < 0.001. Full model output is in **Supplementary Table 2**.

To determine whether genotype-specific differences extended to coordinated network bursting, we quantified population burst properties (**Fig. 4C-H**). Representative euploid and trisomic raster plots and overlayed population bursting revealed genotype-specific population profiles (**Fig. 4C**). We first assessed the burst frequency and found no significant difference (19.8 vs. 16.5 bursts/5 min; p = 0.73, LMM; **Fig. 4D**). The average unit firing rate aligned to population burst onset for euploid and trisomic COs illustrates differences in population burst phenotype (**Fig. 4E**). The population burst peak firing rate (spikes/s normalized by number of units) was higher in euploid COs (52.11 vs. 19.23 spikes/s; p = 0.023, LMM; **Fig. 4F**). Further, burst traces revealed clear differences in the temporal structure of population bursts. Trisomic COs displayed significantly smaller population burst widths (3.01 vs 1.79 s; p = 0.023, LMM; **Fig. 4G**), and faster population burst decay times (2.28 vs. 0.89 s; p = 0.0024, LMM; **Fig. 4H**). This suggests that coordinated network activity terminated more rapidly in trisomic COs. Full statistical results reported in **Supplementary Table 2.**

Together, these MEA findings complement our calcium imaging results and add temporal resolution to the organization of neuronal activity. Calcium results showed that trisomic neurons are more strongly correlated and produce less frequent and briefer calcium events (**Fig 3F-J**); likewise MEA recordings showed lower spike firing rates and briefer events (**Fig 4B, G-H**).

### Trisomic COs display increased inferred GABAergic signaling driven by enhanced GABAergic neuron representation

Given the altered network activity of trisomic COs, we next inferred cell-cell communication from our scRNA-seq data using CellChat (*34*). Among neuronal populations, trisomic COs exhibited a greater number of inferred interactions than euploid COs (3,802 vs. 2,952) but a comparable total interaction strength (92.86 vs. 94.71; **Fig. 5A, B, Supplemental Table 7**). A similar pattern was observed when non-neuronal populations were included (10,790 vs. 8,115 interactions; 229.3 vs. 222.7 interaction strength; **S9A, B**), suggesting that trisomy broadens the predicted cell-cell communication without strengthening it overall.

**Figure 5.**
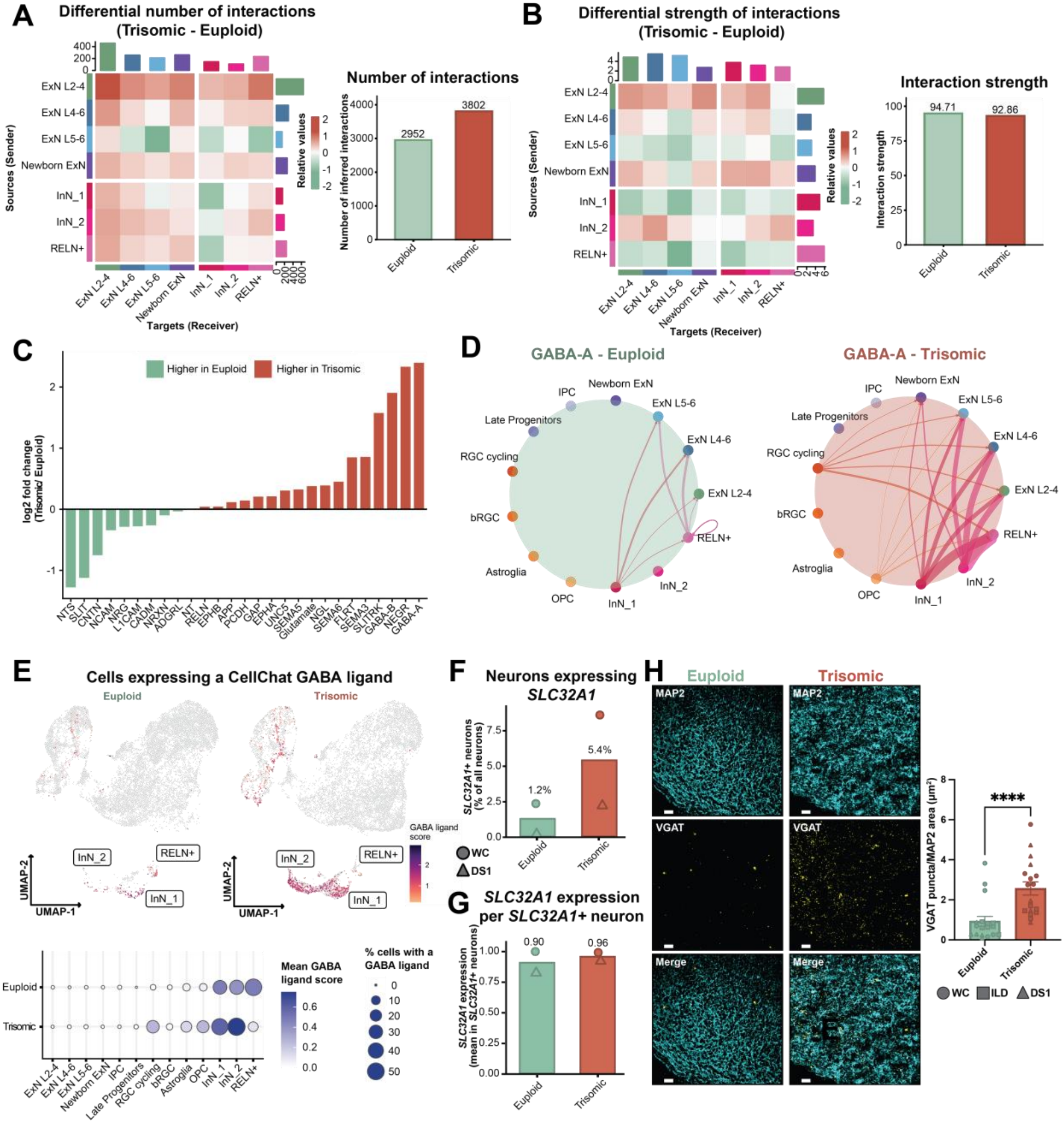
Trisomic COs show increased GABAergic signaling between neurons. (A) Left, differential number of inferred interactions between neuronal populations in trisomic relative to euploid cells. Rows denote sending (source) populations and columns receiving (target) populations; red, more interactions in trisomic COs; green, more interactions in euploid COs. Top and right bars show the total change (sum of absolute differences) in incoming and outgoing interactions for each neuronal sub-type. Right, total number of inferred interactions between neuronal populations, split by genotype (green, euploid; red, trisomic) (B) As in (A), for interaction strength (arbitrary units, calculated probability of all significant ligand-receptor interactions). (C) Signaling pathways that differ between genotypes in neuronal populations, ranked by log2 fold change (trisomic/euploid) in inferred communication strength. Green, pathways higher in euploid CO neurons; red, pathways higher in trisomic CO neurons. (D) Inferred GABA-A signaling among all cell types in euploid (left) and trisomic (right) COs. Lines are colored by sending cell type; line width denotes communication strength (same scale for both genotypes). (E) Top, UMAP of euploid and trisomic cells that express a GABA ligand as defined by CellChat, colored by ligand score. Gray points denote no ligand expression. Bottom, dot plot showing the mean GABA ligand score (color intensity) and percentage of cells expressing GABA ligand (dot size) across cell major cell types in euploid and trisomic COs. **(F)** Percentage of neurons expressing *SLC32A1* (VGAT) in euploid and trisomic COs. Bars show the mean across samples; points show individual samples (n = 2 per genotype), shape denotes line (WC = circles, DS1 = triangles). **(G)** Mean *SLC32A1* expression in neurons with *SLC32A1* expression >0. **(H)** Representative immunofluorescence images of euploid (left) and trisomic (right) COs at 120 DIV, stained for MAP2 (dendrites) and VGAT (presynaptic GABA release). Lower panels show merged regions. Scale bars, 20 µm. Right, VGAT puncta per μm² normalized to MAP2+ area (LMM, difference = 1.609 (95% CI 0.876-2.342), p = 9.837 x 10^-5^). Immunostaining data are from three cell lines: WC (2 differentiations), ILD (2 differentiations) and DS1 (2 differentiations). LMM model included genotype as a fixed effect, and differentiation nested within cell line as random effects. Each point represents one CO (n = 18 euploid, n = 18 trisomic); shapes denote cell lines. Bars show mean ± SEM; ****p < 0.0001. Cell line and differentiation effects, and full model output are in **Supplementary Table 2.**

At the pathway level, signaling pathways enriched in euploid neuronal populations were dominated by axon guidance and neurite outgrowth pathways, including SLIT, CNTN, NCAM, and L1CAM (*35*–*37*) (**Fig. 5C, Supplemental Table 7**). In contrast, trisomic neuronal populations showed increased neurotransmitter signaling, with GABA-A signaling showing the largest increase in trisomic CO interaction strength, followed by NEGR, GABA-B, and SLITRK-mediated pathways (*38*–*40*). These signaling pathway shifts were also present when all cell types were included **(Fig. S9C**), and GABA-A and GABA-B signaling remained among the most increased pathways between neuronal populations **(Fig. S9D).** Together, these results demonstrate that trisomy redirects predicted cell-cell communication pathways away from neurite growth-promoting signaling and toward synaptic transmission, particularly GABAergic signaling, consistent with synaptic programs upregulated in trisomic neurons (**Fig. 2**) and enhanced inhibitory interneuron representations in trisomic COs (**Fig. 1**).

We next assessed which populations drive predicted GABA-related signaling. In euploid COs, predicted GABA-A signaling was sent mainly by InN_1 and RELN+ cells and received primarily by deep-layer ExNs (ExN L4-6 and L5-6; **Fig. 5D**). In trisomic COs, inferred GABA communication was more widespread. InN_1 and InN_2 were the dominant senders, RGC cycling cells and OPCs also emerged as additional senders, and all ExN populations were receivers (**Fig. 5D**).

CellChat defines the GABA ligand as a GABA synthesis enzyme (*GAD1* or *GAD2*) paired with one of three transporters: the vesicular GABA transporter VGAT (*SLC32A1*) (*41*), plasma membrane GABA transporter *SLC6A1* (*42*), and creatine transporter *SLC6A8*, a member of the same SLC6 transporter family as the GABA transporters (*43*, *44*). Based on this threshold, the GABA ligand was highest and most widespread in trisomic InN_1 and InN_2 cell populations, whereas in euploid COs it was most abundant in the RELN+ population (**Fig. 5E, Supplemental Table 7**). This suggests that GABA-A signaling is driven by different sender populations in trisomic and euploid COs (**Fig. S9E**).

Of the CellChat-defined GABA ligands, only VGAT (encoded by *SLC32A1*) is responsible for loading GABA into synaptic vesicles. A high ligand score alone thus does not translate to a high capacity for synaptic GABA release. We therefore quantified *SLC32A1* expression directly. The percentage of neurons expressing *SLC32A1* was higher in trisomic COs (5.4% vs. 1.2%), mirroring the CellChat finding of increased GABA-A signaling in trisomic neurons. However, within the neurons expressing any *SLC32A1*, the mean expression level of *SLC32A1* was comparable between genotypes (0.96 in trisomic vs. 0.90 in euploid neurons) **(Fig. 5F, G)**. A similar pattern was observed within InN populations, with 25.7% of trisomic InNs expressing *SLC32A1* vs 19.6% in euploid, compared to a similar *SLC32A1* mean expression within *SLC32A1+* neurons (0.96 in trisomic vs. 0.88 in euploid**; Fig. S9F, G**). This indicates that the increased GABA-A signaling is likely driven by the relative number of GABAergic neurons rather than from a higher transcriptional capability for GABA packaging and release in InNs.

At the protein level, VGAT+ puncta normalized to MAP2+ area were increased in trisomic COs (0.961 euploid vs. 2.57 trisomic, p = 9.84 x 10^-5^, LMM; **Fig. 5H**), indicating more inhibitory presynaptic terminals. Together, cell-cell communication modeling, *SLC32A1* transcript expression and VGAT quantification point to upregulated GABAergic machinery in trisomic COs. Given that GABAergic interneurons coordinate the timing and frequency of network activity (*45*, *46*), this expansion offers a mechanism for the time-locked activity and increased synchrony observed in our trisomic COs (**Fig. 3J-L**). This points to GABAergic signaling as a key contributor to the trisomic functional phenotype.

### Pharmacological probing of GABA pathway reveals inhibitory input contributes to trisomic functional phenotype

Given the expanded inhibitory population and GABA-A pathway upregulation in trisomic neurons (**Fig 1E**, **Fig 2B**, **Fig 5C**), we next assessed whether other key components of the GABAergic pathway were similarly dysregulated. On the postsynaptic side, the GABA-A receptor, a ligand-gated channel, plays a key role in this pathway and accounts for most fast inhibitory neurotransmission (*47*). We found increased expression scores for Cellchat-defined GABA-A receptor subunits (defined by the co-expression of α and β subunits, with or without γ2) across our clusters between euploid and trisomic cells (**Fig 6A**). When quantified using immunostaining, trisomic COs showed a trend towards increased GABA-A receptor α2 expression (0.271 euploid and 0.328 trisomic, p = 0.074, LMM; **Fig 6B, C**).

**Figure 6.**
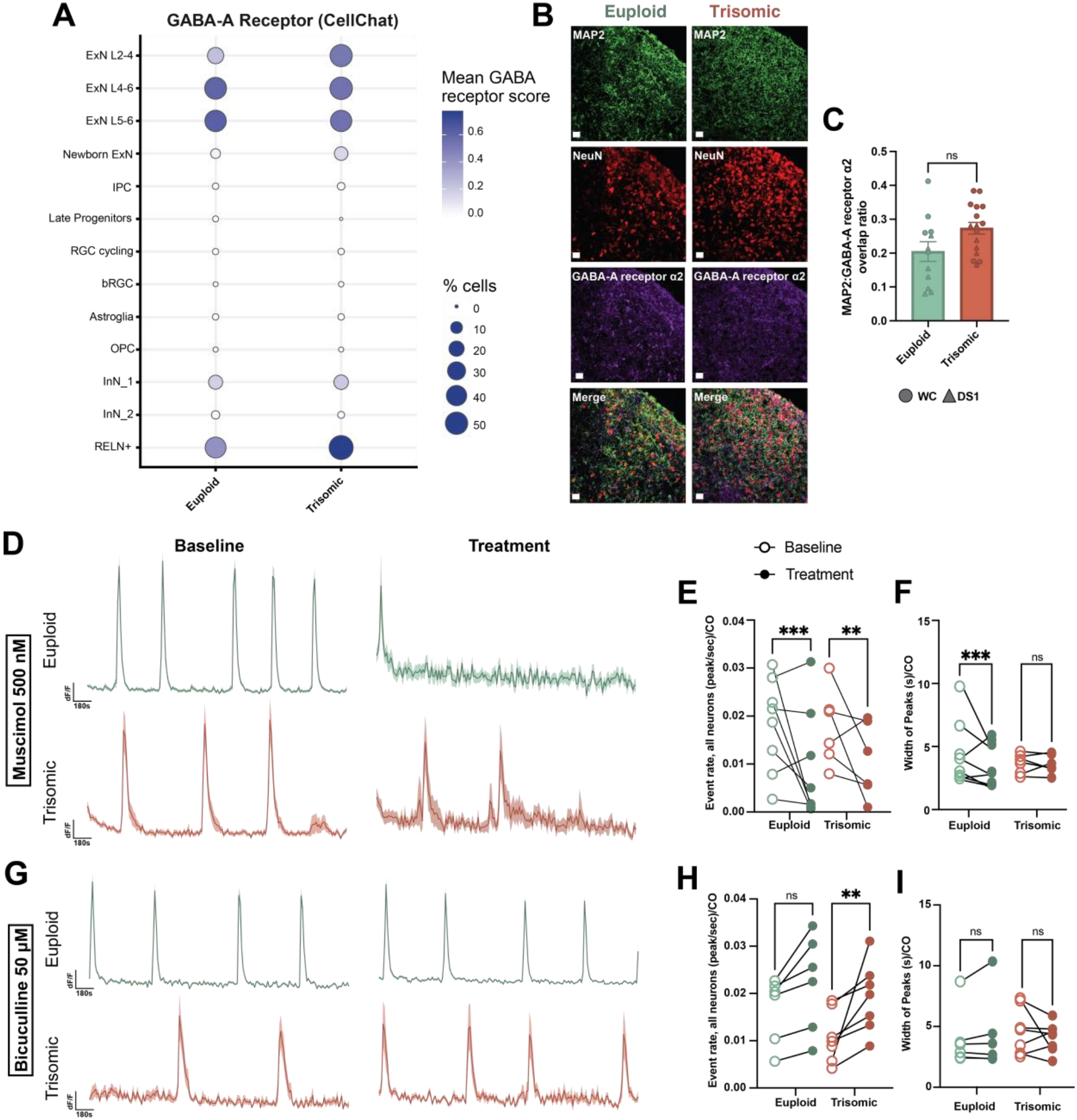
GABA-A receptor expression and responses to GABA-A modulation in euploid and trisomic COs. (**A**) Dot plot of inferred GABA-A receptor signaling scores (CellChat) across major cell populations in euploid and trisomic COs. Color indicates mean GABA-A receptor score; dot size indicates the percentage of cells. (**B**) Representative immunofluorescence images of euploid and trisomic COs stained for MAP2 (dendrites), NeuN (neuronal nuclei) and GABA-A receptor α2 (GABRA2). Scale bars: 20 µm. (**C**) Overlap ratio of GABRA2 with the MAP2 surface. (LMM, difference= 0.057 (95% CI -0.006 - 0.120), p = 0.0737). Immunostaining data are from two cell lines: WC (2 differentiations) and DS1 (2 differentiations). LMM model included genotype as a fixed effect, and differentiation nested within cell line as random effects. Each point represents one CO (n = 12 euploid, n = 17 trisomic). Bars show mean ± SEM. (**D, G**) Representative GCaMP8s ΔF/F traces (mean ± SD across neurons in one FOV) from euploid and trisomic COs at baseline and after 5 min of 500 nM muscimol (**D**) or 50 µM bicuculline (**G**). (**E, H**) Event rate across all imaged neurons (events/s, silent neurons included), averaged per CO, at baseline and after muscimol (**E**; n = 8 euploid, n = 6 trisomic) or bicuculline (**H**; euploid n = 6, trisomic n = 7). Negative binomial GLMM on per-neuron event counts. *Muscimol:* drug, χ²(1) = 34.0, p = 5.6 x 10^-^⁹; genotype × drug, χ²(1) = 0.49, p = 0.49. Rate ratio vs. baseline: euploid 0.21 (95% CI 0.09 - 0.47), p = 6.8 × 10⁻⁴; trisomic 0.29 (0.12-0.73), p = 0.0097. *Bicuculline*: drug, χ²(1) = 19.5, p = 1.0 x 10^-5^; genotype × drug, χ²(1) = 4.12, p = 0.042. Rate ratio vs. baseline: euploid 1.25 (0.90-1.75), p = 0.21; trisomic 1.83 (1.29-2.61), p = 0.0020. (**F, I**) Calcium transient width (s), averaged per CO, at baseline and after muscimol (**F**) or bicuculline (**I**). Lognormal GLMM on per-peak widths. *Muscimol*: drug, χ²(1) = 18.7, p = 1.5 x 10^-^⁵; genotype x drug, χ²(1) = 6.03, p = 0.014. Ratio vs. baseline: euploid 0.78 (0.69-0.89), p = 5.6 x 10^-^⁴; trisomic 0.94 (0.82-1.07), p = 0.42. *Bicuculline*: drug, χ²(1) = 0.08, p = 0.78; genotype x drug, χ²(1) = 1.64, p = 0.20. Ratio vs. baseline: euploid 1.05 (0.88-1.25), p = 0.74; trisomic 0.93 (0.78-1.11), p = 0.51. Lines connect paired baseline and treatment recordings from the same CO. All pharmacology experiments used COs from a single isogenic pair at 130 ± 10 DIV. GLMMs included genotype, drug and their interaction as fixed effects and random effects for CO and FOV. Fixed effects were assessed with Wald χ² tests. Asterisks in **E**, **F**, **H** and **I** indicate Šidák-corrected baseline vs. treatment comparisons within each genotype. A genotype-specific drug response is supported only where the genotype x drug interaction is significant (**H, F**). **p < 0.01, ***p < 0.001; ns, not significant. Cell line effects and full model output are in **Supplemental Table 2.**

With pre- and post-synaptic machinery established, we next probed the extent to which inhibitory signaling functionally contributes to the altered network activity in trisomic COs. We recorded spontaneous calcium activity at baseline and after application of the GABA-A receptor agonist, muscimol, and antagonist, bicuculline (130 ± 10 DIV; WC cell line). Representative baseline and muscimol or bicuculine treatment average traces per FOV (± STD) demonstrate euploid and trisomic-specific drug effects (**Fig 6D, G**). Based on our transcriptomic analysis and baseline calcium results, we expected that if excess GABAergic signaling plays a role in the baseline functional phenotypes in trisomic neuronal networks, then GABA-A activation in euploid networks would recapitulate these phenotypes. Indeed, on average, muscimol reduced the event rate across all imaged neurons (drug effect p = 5.6 x 10^-9^, GLMM; **Fig. 6E**) with no significant differences between genotypes (genotype x drug interaction p = 0.49). In contrast, the event rate of neurons that remained active was unchanged (drug effect p = 0.52; genotype x drug interaction p = 0.83; **Fig. S10A**). Muscimol treatments narrowed calcium transients in euploid but not trisomic COs (euploid ratio = 0.78, p = 5.6 x 10^-4^; trisomic ratio = 0.94, p = 0.42, Šidák; genotype x drug interaction p = 0.014; **Fig. 6F**) and reduced time on (drug effect p = 0.024; **Fig. S10B**) recapitulating trisomic phenotypes. In post hoc comparisons, both reductions were significant in euploid but not trisomic COs, but neither genotype x drug interaction reached significance (time on, p = 0.22; correlated pairs, p = 0.097). Muscimol also reduced the fraction of strongly correlated neuron pairs (drug effect p = 5.2 x 10^-5^; **Fig. S10C**). GABA-A agonism therefore recapitulated some of the temporal features of the trisomic phenotype in euploid COs, narrowing transients and reducing time on. The same width effect was not detected in trisomic COs given that trisomic events are likely already truncated by elevated endogenous inhibition.

We also hypothesized that blocking GABA-A signaling would restore some of the functional alterations we detected in trisomic COs. Broadly, bicuculline treatments increased the event rate across all imaged neurons (drug effect p = 1.0 x 10^-5^, GLMM; **Fig. 6H**). This effect indicates that GABA-A signaling is functionally inhibitory in both euploid and trisomic COs. Noticeably, there was an increase in the event rate of all neurons in trisomic COs (genotype x drug interaction p = 0.042). It was significant in trisomic (p = 0.0020, Šidák) but not euploid COs (RR = 1.25, p = 0.21; **Fig. 6H**). In contrast, the event rate and time on of active neurons rose by similar amounts in both genotypes (event rate: drug effect p = 9.0 x 10^-4^, genotype x drug interaction p = 0.90; time on: drug effect p = 7.6 x 10^-4^, genotype × drug interaction p = 0.90; **Fig. S10D, E**). The larger trisomic response across all neurons therefore likely reflects recruitment of neurons that were silent at baseline rather than increased firing of already active neurons. Bicuculline did not alter transient width (drug effect p = 0.78; **Fig. 6I**) or the fraction of strongly correlated pairs (drug effect p = 0.88; **Fig. S10F**).

Together, these manipulations separate two components of the trisomic phenotype. The larger bicuculline response is consistent with elevated inhibitory tone restraining a subset of trisomic neurons. That restraint acted on participation rather than firing rate. Blockade preferentially recruited neurons that were silent at baseline. Transient width and correlated pairs were likewise unchanged by blockade. Ongoing GABA-A signaling therefore gates which neurons participate in network events. The reduced event rate, narrowed transients, and heightened correlation appear to be established earlier, likely through the altered synaptic density we observe (**Fig 2B-D**).

## Discussion

Recent single-cell multiomic studies in the human fetal DS cortex expanded our understanding of developmental alterations that take place at mid gestation (*6*, *7*). These studies revealed a trisomy-specific heterochronic shift in neurogenesis and a misallocation of neuronal sub-types. Specifically, they found an expansion in InN and superficial layer neuron populations at the expense of deep layer neurons. Using dorsal iPSC-derived COs from isogenic euploid and trisomic lines, we recapitulate these compositional changes and further characterize alterations in synaptic and GABAergic gene programs. We also demonstrate the functional consequences of these changes by using a multimodal approach. Our data show that trisomic neuronal networks display more coordinated but temporally restricted activity. More specifically, calcium imaging showed that more trisomic neurons were active and participated in synchronous networks, yet active neurons fired at a lower rate on average, cumulatively spent less time “on”, and individual calcium events were shorter. MEA recordings supported this profile, showing lower spike rates, and shorter faster-decaying population bursts.

Reduced spiking output has also been reported across other iPSC-derived neuronal models of DS. In human iPSC-derived cortical cultures, trisomy 21 reduces spiking rate and network burst number and frequency, alongside a reduction in excitatory synaptic input (*48*). Similarly, calcium imaging in human trisomic cortical neurons likewise reveals an early reduction in activity together with a loss of synchronized bursting. This persists both *in vitro* and following transplantation into the mouse forebrain and is accompanied by reduced trans-synaptic connectivity (*49*). Reduced neuronal activity has also been reported in the Ts65Dn neocortex, where spontaneous activation is shorter and less frequent and layer 4 regular-spiking neurons are less excitable (*50*). Our recordings agree with these studies at the level of the individual neuron dynamics. Trisomic calcium transients were narrower, neurons spent less time active, fired at a lower event rate and MEA population bursts were shorter and decayed faster. They diverge, however on population engagement, which was consistently increased in trisomic COs. Specifically, a greater proportion of neurons were active, a greater fraction of pairs were strongly correlated, and more neurons were incorporated into a single coordinated network. This divergence might be attributed to a difference in cellular composition, since both human studies profiled networks composed almost entirely of excitatory neurons (*48*, *49*). These studies also report reduced excitatory synaptic input, whereas we find excitatory synaptic density increased, which may reflect the earlier developmental window we sample or the presence of an inhibitory population that shapes excitatory connectivity as it forms. While reduced excitatory drive may suggest largely cell-intrinsic alterations in trisomic excitatory neurons, the tightened temporal structure and increased correlation we observe in our trisomic COs suggest that InNs contribute to this phenotype. This is further corroborated by functional MRI studies that have reported higher regional connectivity and simplified network structure in individuals with DS, which is broadly in line with our synchronous network phenotype (*51*, *52*).

Studies in Ts65Dn mice have long pointed to excess inhibition, with enhanced inhibitory tone suppressing LTP and GABA-A antagonists improving cognition (*9*, *10*). This excess has been linked to the overproduction of interneurons (*6*, *7*). Moreover, alterations of cortical GABAergic circuits in Ts65Dn mice produce reduced pyramidal neuron spiking alongside enhanced coupling to network oscillatory activity (*53*), a phenotype that resembles the lower spike rates and increased neuronal correlation we observe in our trisomic COs.

We propose that one way trisomy alters network function is by influencing the number of InNs. Of note, the InN expansion in our dorsally patterned trisomic COs occurs without ventralization of the progenitor pool(*54*). Instead, it involves a population of dorsally born InNs that emerges around mid-gestation (*30*) and expands in the DS human cortex during this period (*6*, *7*). As this population matures, it resolves into subpopulations with cortex-like (InN_2; *SCGN, ST18*) or olfactory bulb-like (InN_1; *PBX3, TSHZ1*) identities. Both are transcriptionally distinct from interneurons derived from ventral progenitors, and both were enriched in trisomic COs. These findings suggest that trisomic dorsal progenitors may be intrinsically biased toward this locally generated GABAergic fate.

On a molecular level, a greater proportion of trisomic neurons expressed *SLC32A1* (with comparable expression per expressing neuron). This expression was supported by increased VGAT puncta density at the protein level. This indicates an increased GABA release capacity related to an increase in InNs rather than greater output per InN. Further, GABA signaling and chloride transport genes were upregulated in trisomic neurons independent of subtype composition. Inferred cell–cell communication further predicted that GABA-A signaling is more widespread in trisomic COs, and GABA-A receptor α2 protein expression trended upward to support this. Thus, trisomy may enhance inhibition both by expanding the InN population and by increasing postsynaptic responsiveness to GABA. Because GABA-A receptors mediate most fast inhibitory transmission, changes in this pathway are likely to shape the temporal dynamics of the network activity we see in our functional analysis (*45*).

Excessive Inhibition in trisomy is only one component of the synaptic remodeling we observe. The synapse assembly programs upregulated in trisomic neurons spanned both excitatory and inhibitory machinery, and structurally, PSD95+, SYP+ and VGAT+ puncta were all increased. A comparable arrangement has been reported in DS mouse models, where triplication of the HSA21 gene *DSCAM* drives excessive perisomatic GABAergic innervation of pyramidal neurons alongside increased excitatory drive (*55*). This coordinate expansion of both synaptic arms is likely what gives rise to the trisomic phenotype, and our single-neuron and population-level measures capture both halves of it—more neurons active and correlated as excitatory connectivity expands, each firing less often and for less time as inhibition rises.

Functional pharmacological manipulation of GABAergic signaling confirms that GABA-A signaling is inhibitory in both euploid and trisomic COs at this stage. Muscimol reduced and bicuculline increased activity in both genotypes. This is notable because GABA-A signaling is depolarizing in immature neurons (*56*) and in Ts65Dn mice, where NKCC1 overexpression allows for GABA-induced depolarization in adulthood (*57*). Muscimol reproduced key features of the trisomic phenotype in euploid COs. Increasing GABA-A signaling narrowed calcium transients and reduced time on, two temporal features that distinguish trisomic networks at baseline. This suggests that GABA-A activation can shorten neuronal events. Given that trisomic width of peak measurements were less sensitive to muscimol, trisomic events are likely already truncated by elevated inhibition and there is less room for exogenous agonism to shorten them further. These findings implicate increased inhibitory tone as a contributor to the temporally restricted neuronal phenotype in trisomic neurons. Muscimol also lowered the event rate across all imaged neurons but left the rate of neurons that remained active unchanged, indicating that it reduced aggregate activity by silencing neurons rather than by slowing those that continued to fire. Surprisingly, two muscimol effects did not align to the trisomic baseline phenotype. Muscimol reduced the number of active neurons and the fraction of strongly correlated pairs, whereas trisomic COs show more active neurons and higher correlation. Altogether, the muscimol response in our COs suggests that elevated GABA-A tone is not sufficient on its own to reproduce the trisomic baseline synchrony we observe. It is, however, sufficient to produce temporal restriction as muscimol shifted euploid networks toward a trisomic-like profile of narrower transients and reduced time on.

Bicuculline tested the counter effect. Removing GABA-A signaling increased the event rate across all imaged neurons and did so more in trisomic COs. Because the event rate of already active neurons rose by similar amounts in both genotypes, the larger trisomic response reflects recruitment of neurons that were silent at baseline rather than faster firing of neurons that were already active. This is the most direct evidence in our data that suggests elevated inhibitory tone restrains a subset of trisomic neurons. Notably, trisomic COs contain a greater proportion of active neurons at baseline despite this restraint, indicating that the expanded participation is established upstream of GABA-A tone and that blockade reveals a further reserve of neurons held silent by it. Acute blockade altered neither transient width nor the fraction of correlated pairs, suggesting that these features are not exclusively driven by GABA-A signaling. Longer-term manipulation of GABA-A signaling would be required to test whether these characteristics can be remodeled. Together with our muscimol results, this demonstrates a likely interplay between the increased synaptic organization and increased inhibitory tone that, together, shapes the single neuron and network activity patterns of trisomic neural environments.

Trisomic networks were characterized by activity that was both temporally restricted and more synchronous. Although these features might appear to be at odds, they are mechanistically compatible if the two arms of the synaptic change act on different properties of network activity (*45*, *46*, *58*). Our pharmacology is consistent with this division; GABA-A agonism shortened events and reduced time on, reproducing the temporal arm, but moved participation and correlation in the direction opposite to the trisomic baseline, indicating that the synchrony arm is not set by GABA-A tone. A comparable dissociation was described in the developing visual cortex of the Fmr1 knockout mouse, where the frequency, amplitude and duration of spontaneous network events were unchanged while pairwise correlations between neurons increased (*59*), indicating that event frequency and population correlation can be altered independently in a developing cortical network. Together with our functional MEA results, this suggests that enhanced inhibition in trisomic COs acts primarily on the duration of network events while the frequency of coordinated population bursts remained unchanged.

Several limitations of our study should also be considered. Dorsal COs lack ganglionic eminence-derived interneurons, so their inhibitory population consists only of dorsally born InNs and only partly reproduces the E/I composition of the developing cortex. Assembloids combining dorsal and ventral organoids would allow the migration and integration of different InN populations into glutamatergic circuits to be studied. We also examined a single timepoint, so whether these changes persist, resolve or invert at later stages of CO development remains open. Sampling across a longer culture period, and xenotransplantation into rodent cortex to provide host synaptic input and a maturation-promoting environment, could address this question (*60*, *61*), Furthermore, despite the observed increase in the synaptic programs in trisomy and enhanced neuronal synchrony in trisomic COs, we did not assess neuronal morphology. Future studies examining axonal length and dendritic arborization will be needed to establish a structure/function correlation. Finally, future work can uncover whether the functional consequences of trisomy depend on excitatory neuron subtype. In both our COs and the fetal trisomic cortex, superficial-layer excitatory neurons were overrepresented, and deep-layer populations were reduced. Superficial-layer neurons also showed the greatest transcriptional and synaptic remodeling. Given that superficial- and deep-layer neurons serve different roles in the cortex and differ in intrinsic excitability and synaptic connectivity (*62*, *63*), future work using layer-specific calcium sensors for example, could test whether this redistribution of subtypes contributes to altered network function.

Altogether, our findings identify altered inhibitory signaling as an early feature of trisomic cortical development that shapes network activity before circuits mature. Trisomy 21 expanded the inhibitory neuron population, matching the trisomic fetal cortex at mid-gestation, when cortical circuits first assemble. This expansion was accompanied by upregulated synaptic and GABAergic programs and by networks that were more synchronous but more temporally restricted, with neurons spending less time active and events terminating sooner. Pharmacological manipulation implicated GABA-A signaling directly. Receptor activation shifted euploid networks toward the trisomic temporal profile, while receptor blockade increased activity more in trisomic COs by recruiting neurons that were silent at baseline. Because inhibitory signaling during this window helps shape network activity (*56*), early changes in InN abundance and GABAergic gene expression could set the conditions under which cortical circuits mature and establish the trajectory for later circuit dysfunction. Heightened network synchrony may also bear on the elevated incidence of seizures in DS (*3*) and on the altered synaptic function and seizure susceptibility reported in humanized trisomic mice (*13*). Targeting inhibitory signaling during development may therefore offer a window to rebalance network function.

## Materials and Methods

### Dorsal CO generation

Dorsal cortical organoids (COs) were generated and cultured using a modified published protocol(*64*). Modifications include individual CO culture and the transition to NAM media at 90 DIV(*33*). Cell lines used in this study are listed in **Supplementary Table 2**. At 65% confluency, induced pluripotent stem cells (iPSCs) were washed with PBS, and dissociated with Accutase (cat. 7920, STEMCELL Technologies, Vancouver, BC, Canada). Dissociated cells were then homogenized into a single-cell suspension, centrifuged and resuspended in mTeSR plus with 50 µM of Rock Inhibitor (cat. 12-541-0, Fisher Scientific, Pittsburgh, PA, USA) and Primocin (1:500; cat. ant-pm-1, Invivogen, San Diego, CA, USA). Cells were seeded in a low adherence V-bottom 96 well plates (cat. MS-9096VZ, S-Bio Prime, Constantine, MI, USA), at a density of 15,000 cells/well/150 µL of media. On day one, a 100 µL media change was made with TeSR-E6 (cat. 0596, STEMCELL Technologies) supplemented with 2.5 µM of Dorsmorphin (cat. P5499, Millipore Sigma, Burlington, MA, USA) and 10 µM SB-431542 (cat. S4317, Millipore Sigma). This was repeated daily on days 3-6. At day 7, media composition was switched to a basal medium [Neurobasal A Medium (cat.10888022, Life Technologies, Carlsbad, CA, USA) containing B-27 supplement without vitamin A (1:50; cat. 12587, Life Technologies), GlutaMax (1:100, cat. 35050061, Life Technologies), 100 U/mL Penicillin/Streptomycin (1:100, cat. 15140122, Life Technologies) and Primocin (1:500; cat. ant-pm-1, Invivogen)]. This media was supplemented with fibroblast growth factor 2 (FGF2; 20 ng/mL, cat. 233-FB-25/CF, R&D Systems, Minneapolis, MN, USA) and epidermal growth factor (EGF; 20 ng/mL, cat. 236-EG-200, R&D Systems).

At day 18, COs were transferred to 24-well ultra-low attachment plates (cat. 07-200-602, ThermoFisher Scientific) with one CO per well. Media changes were conducted every other day. Starting at day 25, basal media was supplemented with brain-derived neurotrophic factor (BDNF; 20 ng/mL, cat. AF-450-02, PeproTech, Waltham, MA, USA), neurotrophic factor 3 (NT3; 20 ng/mL, cat. 450-03, PeproTech) and 1% Geltrex (cat. A1569601, Thermo Fisher Scientific, Rockford, IL). From day 40 onwards, COs were maintained in basal media with 1% Geltrex.

At day 90, COs began transition to a neuronal maintenance medium [BrainPhys Neuronal Medium (cat. 05790, Stemcell Technologies) supplemented with B-27 supplement (1:50, cat. 17504044, ThermoFisher Scientific), N2 (1:100, cat. 17502048, ThermoFisher Scientific), 10 mM 20% d-glucose (cat. G7021, Millipore Sigma), lipid concentrate (1:500, cat. 11905031, ThermoFisher Scientific), 56.779 mM ascorbic acid (cat. 4403, Millipore Sigma), Penicillin/Streptomycin (1:100, cat. 15070063, ThermoFisher Scientific), and Matrigel (1:100, cat. 356234, Corning)](*33*). Media composition was adjusted in increments of 20% for 5 consecutive media changes, until composition reached 100% neuronal maintenance media. COs were then maintained in neuronal maintenance media throughout the duration of experiments.

### CO viral transduction

For fluorescence imaging, COs were transduced using AAV vectors. Information for each virus and titers used can be found below in **Supplementary Table 8**.

For viral infections, COs were moved to a 1.5–mL eppendorf tube and incubated for 30 min at 37°C in 20 μL of maintenance media with 0.5 μL of AAV (Reagent Table 1). After 30 min of incubation, 300 μL of maintenance media was added, and the COs were incubated at 37 °C overnight. On the following morning, COs were moved back to low-attachment 24-well plates. Starting on 120 DIV, verified fluorescent COs were used for live-cell imaging and histology.

### CO calcium imaging

Calcium activity was assessed in COs derived from 2 trisomic cell lines and from 2 of their corresponding isogenic euploid control lines expressing the calcium indicator GCaMP8s. Differentiations are summarized in **Supplementary Table 2**. Each CO had 3 representative fields of view (FOV) assessed. Time series were captured on the Zeiss LSM 710-Live Duo Confocal at 1 Hz for 180 seconds using a 10X 0.45 aperture objective and incubator attachment (5% CO_2_ and 37 C, PeCon). Each FOV had 35 manually selected regions of interest (ROIs) corresponding with neuronal somas. One background ROI was also selected for normalization.

Analysis was done by selecting 35 individual neuron cell body ROIs by hand (using a mean intensity projection) in each time series and subtracting the background based on a measured non-neuronal ROI. The activity trace for each neuron was calculated as (F-F_o_)/F_o_ = ΔF/F_o_; the mean fluorescence of the neuron (mean fluorescent intensity value of the ROI) at each time point, F, normalized by F_o_, the mean of the lowest 1% of measurements for that neuron over the entire trial (*i.e.* the mean of the bottom 1% of measured values). ΔF/F_o_ of measured neurons were plotted on activity heatmaps as in (**Fig 3C**). Neuron activation events were detected using a peak prominence of .5 in the fluorescence trace (via Peak Prominence peak detection in Matlab). A neuron was considered “active” if it had at least one flagged peak during the 180 second time series. The number of peaks was averaged over 180 seconds was used to define the event rate.

#### Pharmacological Treatment

Pharmacological manipulation was performed with GCaMP8s expressing COs at 130 DIV ± 10. Treatment was performed using 1 µM TTX, 50 µM Bicuculine, or 500nM Muscimol. Imaging was performed prior to treatment and after a 5-minute incubation period with the compound.

TTX- Data collection was performed on one baseline FOV, and one treatment FOV. Analysis was done by selecting 10 individual neuron cell body ROIs in the baseline recording. The same neuron cell bodies were analyzed for the treatment recordings. Data processing was conducted as described above.

Bicuculine/Muscimol- Data collection was performed on 2-3 baseline FOVs and 2-3 treatment FOVs. Analysis was done by selecting all visible individual neuron cell body ROIs per FOV. Data processing was conducted as described above.

#### Synchrony

Synchrony of detected normalized signals was calculated using 3 different metrics. For each, self-correlations and duplicate pairwise comparisons were excluded. (1) Pair-wise correlation was assessed by calculating the Pearson correlation coefficient between all possible neuron pairs within each FOV. Correlation matrices were generated using normalized calcium fluorescence traces with only unique pairwise comparisons retained for analysis. The fraction of neuron pairs exhibiting strong positive correlations (r > 0.5) was calculated for each organoid by dividing the number of highly correlated pairs by the total number of pairwise comparisons.

The (2) network component analysis was done by thresholding the pairwise correlation (r > 0.5) to generate a binary adjacency matrix. Connected components were identified from the resulting assessment, and the size of the largest connected component was calculated for each FOV.

#### Width of Peak

Width of peak was defined as the duration of the calcium transient at half of its maximum amplitude. Peak widths from all detected events within a neuron were averaged.

#### Time on

Time on was defined as the sum of width of peak quantifications per neuron. Each neuron was represented by one cumulative time on value.

For all functional analysis, values from individual FOVs were averaged to obtain a single measurement per CO. CO values were used as the experimental unit for all statistical comparisons.

### Electrophysiology

#### MEA plating

The Maxwell Biosystems MaxOne Multielectrode Array (MEA) system (MaxOne, Maxwell Biosystems AG, Zurich, Switzerland), in conjunction with MaxOne chips, was used for conducting electrophysiological experiments. At day 90 DIV COs were attached to the high-density MEA chips pre-treated with PDL [cat. A3890401, Gibco, Thermo Fisher Scientific, Grand Island, NY, USA] and laminin [cat. 23-017-015, Invitrogen, Waltham, MA, USA] in accordance with manufacturer’s instructions. Attached COs were cultured with maintenance media (1 mL) and transitioned to NAM as specified in our CO generation protocol. COs were maintained for at least 3 weeks before the start of recording.

#### MEA recording

Baseline MEA recording began at 125±10 DIV and was always done in an incubator (5% CO2 at 37 °C). Electrode selection was done based on identified “Hot spots” from activity scans (sparse 7x scans of configurations localized to CO attachment). These “hot spots” identified biological electrical activity across the surface of the adhered CO. Maxwell Biosystem’s Network Assay was then used for a 5-minute recording.

#### Electrophysiology quantification

After preprocessing the voltage data, we used Kilosort4 for automated spike sorting (*65*). We then verified the clusters via manual curation and excluded obvious noise clusters or non-neural waveforms.

Spikes from all retained units were combined into a population spike train and smoothed with a 500 ms boxcar kernel. The smoothed population firing rate was then divided by the number of units to obtain the average firing rate per unit.

Population raster plots and firing rate plots across euploid and trisomic COs (e.g., Fig. 4D) exhibit striking population-level bursting patterns. To find candidate burst peaks we used MATLAB’s findpeaks function. To be considered a burst peak, a peak had to exceed the greater of 1.4 times the median smoothed rate or 15% of the recording’s maximum rate, have prominence of at least 50% of the maximum rate, width of at least 250 ms, and be at least 1 s from another candidate peak. Candidate peaks were then classified by amplitude: peaks greater than 70% of the median candidate peak amplitude were retained as population bursts.

### Fixation, cryoprotection, and Immunohistochemistry

For immunohistochemistry (IHC), COs were fixed 4% paraformaldehyde (PFA) overnight. The following day, COs were moved to 30% sucrose until sunk for cryoprotection. The COs were embedded in 30% sucrose/Optimal Cutting Temperature compound (OCT; Sakura Finetek, Torrance, CA, United States) at 60:40 ratio and sectioned at 12 μm. Slides were kept at -80°C until use. Sections were washed three times with 0.25% Triton X-100 in PBS (PBS-T), blocked for 1 hour at room temperature (RT) in 5% normal donkey serum in 0.25% PBS-T. Next, the sections were incubated with the primary antibodies diluted in the blocking buffer at 4°C overnight. The next day, slides are washed three times with PBS-T(10 minutes), followed by an incubation with secondary antibodies (in blocking solution) for an hour at RT. Slides are washed two times with PBS-T and once with PBS. They are then coverslipped with ProLong™ Gold Antifade Mountant with DAPI or without DAPI depending on experiment needs (Thermo Fisher Scientific, Waltham, MA, United States). The antibodies used are summarized in **Supplemental Table 7.**

### Imaging and image analysis

#### Neuron sub-type quantification

Z-stacks at a z-step size of 1 µm were acquired for each CO using Slideview VS200 slide scanner (Evident Scientific, Waltham, MA, USA) with a 20X objective. Quantificaiton was performed on using QuPath v0.7.0 (*66*), using maximum intensity projections (MIPs). For each image, total cell number was quantified based on DAPI expression using the “Cell detection” function. A threshold was manually set for each fluorescent label using the “Create single measurement classifier” function. Positive cells were selected using “nucleus: mean” for NeuN, SATB2, and CTIP2. Once all markers were classified, object classifiers were applied sequentially to identify colocalized markers. Measurements were documented with the “Show annotation measurements” function.

#### Synaptic marker quantification

For each CO, 2-3 sections from 2-3 slices were imaged using a spinning disk confocal microscope (BC43, Andor Technology, Oxford Instruments, High Wycombe, UK) with a 40X/NA1.3 oil objective at a z-step size of 0.3µm. Images were saved in the “IMS” format and quantification was performed on Imaris 10.2.0 (Bitplane, Belfast, UK).

The MAP2 object is generated through the Surface tool with Smoothing at 0.612µm and Background Subtraction at 1.00µm. Thresholding is manually adjusted for each image. For Imaris Machine Learning (ML) Segmentation, a spot creation ML model is created using 3 randomly selected training images. In the starting image, spots are manually designated as either “Spots” or “Background” and then “Train and Predict” is applied; this process is repeated for 2 to 3 cycles until the model can reasonably predict between “Spots” and “Background.” This model is saved and applied on to the second image, repeating the training cycle. This is repeated for the third image. Individual models are generated for each cell line and synaptic marker. The Synaptophysin and PSD-95 objects are generated through the Spot tool with an “Estimated XY Diameter” of 0.90+/-0.10µm and 1.00µm, and “PSF Elongation along the Z-axis” of 1.40+/-0.1µm and 1.50µm, respectively, with Background Subtraction. Spots were filtered through Imaris ML Segmentation: the model is applied, and some additional spots are manually designated as either “Spots” or “Background” to fit the model.

Colocalization of Synaptophysin and PSD-95 puncta is defined as spots within 1µm of each other and within 1µm of the MAP2 surface, calculated with Imaris and MATLAB (MathWorks, Natick, MA, US). Puncta were normalized to MAP2 surface area.

The MAP2 surface object and VGAT spots were generated with the same methods as Synaptic Markers. VGAT puncta are defined as spots within 1µm of the MAP2 surface. Puncta were normalized to MAP2 surface area.

#### GABA-A receptor quantification

For each CO, 2 sections, and 2 images per section were acquired using the Andor BC43 Benchtop Confocal Microscope (Andor Technology, Oxford Instruments, High Wycombe, UK) with a 40X/NA1.3 oil objective at a z-step size of 0.3µm. Images were saved in the “IMS” format and quantification was performed on Imaris 10.2.0 (Bitplane, Belfast, UK).

MAP2+ and GABA-A receptor alpha 2+ area was identified using the Surface tool in Imaris, with MAP2, and GABARA signals assigned to channels 1 and 2. Surface detection was initiated using the default settings, followed by manual threshold adjustment and activation of surface classification. The advanced settings were adjusted to achieve a minimum-to-maximum intensity ratio of approximately 100:1000. Machine learning (ML) segmentation was used to distinguish foreground signal from background. The model was trained on 2–3 representative images through manual classification of signal and background, followed by iterative training and prediction. The resulting batch parameters were saved and applied to subsequent images.

MAP2+ neuronal structures were segmented using the Surface tool. An ML segmentation model was trained on 2-3 representative images to distinguish MAP2+ signal from background through manual classification and iterative training. The trained model was subsequently applied to the remaining images to generate MAP2 surfaces.

GABA-A receptor alpha 2-associated fluorescence was quantified by generating a separate GABA-A receptor alpha 2 surface using the same general surface-generation workflow. The volume overlap ratio between MAP2 (Surface 2) and GABARA (Surface 3) was extracted from the Imaris surface statistics. These measurements were exported for each image for subsequent quantitative analysis. Quantification for 4 images were averaged per CO.

### Single cell RNA library preparation and sequencing

#### Single-cell dissociation

CO dissociation was performed at 121 DIV for differentiation 1 and at 123 DIV for differentiation 2. Four COs per line (2 from each differentiation, euploid and trisomic, WC and DS1) were pooled per sample and dissociated using the Worthington Papain dissociation system (cat. LK003150, Worthington Biochemical Corp., Lakewood, NJ, United States) as previously described.

Cell viability was assessed using Trypan Blue and the Countess 3 Automated Cell Counter (Thermofisher). Cell samples at a viability of at least 86% were used for processing with a target capture of 4000 cells/sample. Single-cell RNA sequencing was done according to 10X Genomics Chromium single cell system protocol. Sequencing was done in collaboration with the Single Cell Sequencing Core at Boston University School of Medicine.

#### Data Pre-processing and Quality Control

Sequencing data processing and quality control were performed as previously described using the 10X Genomics Cell Ranger V3 pipeline and Seurat package (v 5.0.0 and R v4.4.0) (*25*, *67*). Cells with < 350 UMIs, Genes < 300, >20% mitochondrial reads were excluded. In addition, genes with low library complexity, defined by log10 (genes to UMI ratio) < 0.8 were excluded. We normalized the data and stabilized variance using a negative binomial regression model by implementing the SCTransform (v0.4.3) function on the raw count matrix (*68*). Dimensionality reduction (PCA) was then performed. To account for technical variation and inter-sample batch effects, Harmony (v1.2.0) (*69*) was applied to the top 30 PCs using individual samples as the batch covariate. Harmony converged after 4 iterations and corrected embeddings were used for downstream analysis.

#### Cell Cluster Identification

Uniform Manifold Approximation and Projection (UMAP) dimensionality reduction was performed using harmony embeddings and SCTransform corrected assay. To identify clusters in reduced dimensional space, a shared nearest-neighbor graph was built on the UMAP embeddings and Louvain clustering (resolution 0.22, Seurat) was applied, resulting in 21 clusters. Cluster characterization was then performed using log-normalized and scaled RNA counts. Clusters were annotated with canonical markers and merged into 13 cell types (**Figure S2**, **Supplemental Table 1**), which were used for all downstream analyses. Interneuron identity was assessed using markers described by Keefe et al. 2025 (*30*), and the percentage of cells with more than 0 counts for each marker combination was calculated per sample (**Figure S2)**.

#### DGE analysis and Gene Ontology

Differential gene expression between trisomic and euploid COs was computed by pseudobulk analysis. In short, cells were subset by cell type and their raw RNA counts summed per replicated sample. These were analyzed using edgeR (v4.2.0) quasi-likelihood pipeline: Genes were filtered with edgeR’s filterByExpr function; normalization factors were computed with calcNormFactors; and dispersions were estimated with estimateDisp. Expression was modeled as ∼line + genotype to compare genotypes within each isogenic line, and the genotype effect was tested with robust quasi-likelihood F-tests (glmQLFit and glmQLFTest). Genes were considered differentially expressed if they reached a Benjamini-Hochberg adjusted p-value < 0.05.

Differentially expressed genes upregulated in trisomic and in euploid COs from all neuronal population were analyzed separately with Enrichr (enrichR v3.4) against the GO Biological Process, Cellular Component and Molecular Function 2025 libraries. Gene lists with less than 5 terms were excluded. Terms were considered enriched if they reached a Benjamini-Hochberg adjusted P < 0.05 and contained at least three overlapping genes. Terms describing non-neural organ systems were excluded (**Fig. S7, Supplemental Table 6**), and the remaining terms were manually grouped into broad functional categories.

#### Composition-adjusted gene set enrichment

To distinguish expression changes within neuronal subtypes from changes in subtype proportions, neuronal expression was reconstructed within each isogenic line as the proportion-weighted sum of subtype expression (counts per million, at least 15 cells per subtype and sample). InN_1 and InN_2 were combined because InN_2 did not meet the cell threshold in every sample. Log2 fold changes between trisomic and euploid COs were calculated using either trisomic subtype proportions (observed) or euploid subtype proportions (composition-adjusted), then averaged across lines. Genes were ranked by log2 fold change and tested by gene set enrichment analysis (fgsea v1.30.0, 10,000 permutations) against MSigDB GO Biological Process gene sets. Gene sets were considered enriched if they reached a Benjamini-Hochberg adjusted P < 0.05.

#### Cell type composition

Differences in cell type composition between trisomic and euploid COs were tested with sccomp (ver 1.8.0), modeling cell counts per sample as ∼line + genotype. Cell types with a false discovery rate < 0.05 were considered differentially abundant. For comparison with fetal cortex data, log2 ratio of trisomic to euploid cell type fractions were compared in both datasets.

#### Fetal Cortex alignment

To align the organoids’ developmental maturity to fetal human data, organoid cells were compared to the fetal cortex reference of Vuong et al. (*6*). Unknown, vascular and microglial reference cells were excluded, and the remaining reference clusters consisted of 15 cell types. Reference labels were transferred to organoid cells with Seurat (FindTransferAnchors with SCT normalization and the reference RPCA reduction, 30 dimensions; TransferData), and organoid cells were projected onto the reference UMAP with MapQuery. For each CO cell type, the fraction of cells assigned to each reference label was calculated.

#### Developmental staging

Pseudobulked gene expression profiles were generated in COs and reference fetal data by summing counts within groups and normalizing as log1p transformed counts per million, requiring at least 10 cells per pseudobulk. CO counts were grouped by cell type x sample x genotype, and reference counts by cell type x genotype x donor x gestational week. Spearman correlations between CO and references profiles were computed over the 2,000 most variable reference genes excluding chromosome 21 genes. Each CO cell type was compared with the reference cell types that received at least 10% of its transferred labels, weighted by the fraction of cells assigned, and among genotype-matched pairs. Correlations were averaged across donors and cell types to obtain one value per sample and gestational week. Results were summarized per genotype as the mean ± standard error across samples with a LOESS fit (span 0.8). To infer the developmental age of each CO cell type, both trisomic and euploid CO profiles were compared with euploid reference donors only, using the same cell type matching as above. For each fetal sample and CO cell type, correlations were plotted against gestational week and fit by LOESS (span 1). The gestational week at the maximum of the fitted curve was averaged across samples of each genotype and defined as inferred age.

#### Concordance with fetal trisomic gene expression

Gene sets upregulated and downregulated in trisomy were derived from the reference by pseudobulk analysis per cell type and donor with edgeR, as above, adjusting for tissue source and sex (**Supplemental table 4)**. Chromosome 21 genes were excluded throughout. For each cell type and direction, the top-ranked genes by signed −log10 P were kept, in proportion to the estimated fraction of non-null genes (limma ver 3.60.6 propTrueNull). Sets with <10 genes were excluded. CO genes were ranked by signed −log10 P from the trisomic versus euploid comparison, and enrichment of the matched fetal gene sets was tested with fgsea. Each CO cell type was matched to the reference cell type most frequently assigned to it by label transfer, and normalized enrichment scores of downregulated sets were sign-inverted for visualization. Gene sets were considered enriched if they reached a Benjamini-Hochberg adjusted P < 0.05.

#### Inference of cell-to-cell communication with CellChat

Cell-cell communication patterns from log-normalized expression data were inferred using CellChat v2.2.0 (*34*). We calculated communication probabilities to identify significant ligand-receptor pairs (p < 0.05) using the CellChatDB human database following standard work flow (*34*). CellChat was run separately on euploid and trisomic COs for all cell types. In short, communication probabilities were computed for over-expressed ligand-receptor pairs, significant interactions (p < 0.05) were retained, and cell groups with fewer than 10 cells were excluded. The euploid and trisomic objects were then merged to compare the number of interactions, interaction strength (copareInteractions) and information flow of each signaling pathway (rankNet). Neuron-to-neuron communication was calculated by selected interactions in which both the sender and receiver were neuronal cell types. Differences in information flow were tested with a paired Wilcoxon test (rankNet). For the GABA-A pathway, communication probabilities and the contribution of individual ligand-receptor pairs were examined.

### Statistical testing

For all calcium imaging, MEA, and IHC experiments, the cortical organoid (CO) was the experimental unit (n = 31 euploid COs, n = 34 trisomic COs); neurons, fields of view (FOVs) and peaks were treated as repeated observations nested within COs. Baseline calcium imaging was collected from 2 isogenic lines (WC and DS1) across 8 independent differentiations (35 ROIs per FOV). Pharmacological calcium imaging experiments comprised 6 euploid and 7 trisomic COs (bicuculline) and 8 euploid and 6 trisomic COs (muscimol), each with one differentiation and recorded at baseline and after drug application (2–3 FOVs per CO per condition).

#### Single-cell RNA sequencing

The replicate was the pooled sample (line x genotype x differentiation), and statistical testing was performed on pseudobulk counts or per-sample cell counts as described in the corresponding sections.

#### Calcium imaging

Baseline measures were averaged per CO and analyzed with linear mixed models (lme4 v2.0.1; lmerTest v3.2.1; Kenward-Roger degrees of freedom). Genotype and cell line were fixed effects and differentiation was a random intercept. Peak widths and time active were log-transformed. Model fit was checked with simulated residuals (DHARMa v0.4.6), Shapiro–Wilk tests and Cook’s distance. No COs were excluded.

Pharmacological experiments were analyzed at the level of individual neurons, peaks or FOVs with generalized linear mixed models (GLMMs; glmmTMB v1.1.9). For each measure, the distribution was chosen as the biologically plausible candidate (negative binomial types 1 and 2, truncated negative binomial, binomial, beta-binomial, Gamma, log-normal) with the lowest Akaike information criterion (AIC). Model fit was checked with simulated residuals (DHARMa). If a distribution was fixed for consistency across datasets rather than by AIC, this is stated in **Supplemental Table 2.** Models included genotype, drug condition and their interaction as fixed effects. Random intercepts were included for CO and for FOV nested in CO; peak-level models also included a random intercept for neuron. Fixed effects were tested with Type III Wald χ^2^ tests. As a robustness check, each measure was also averaged per CO and analyzed with a linear mixed model (genotype x drug, CO as a random intercept). The influence of individual COs was assessed by refitting each model with one CO left out at a time.

Estimated marginal means and contrasts (emmeans v2.0.4) are reported as ratios (rates, widths, time active) or odds ratios (proportions) with 95% confidence intervals. Planned post hoc comparisons in pharmacological experiments (drug vs. baseline within each genotype; trisomic vs. euploid within each condition) were Šídák-corrected. Degrees of freedom for contrasts were based on the number of COs. Whether genotype effects differed between cell lines was assessed in exploratory models including a genotype x line interaction.

*MEA.* Firing rate was analyzed per unit with a negative binomial GLMM of spike counts, with a random intercept for CO. Line was not included in the model because MEA data was restricted to WC. Burst frequency was modeled as the number of bursts per CO (negative binomial GLM). Burst peak firing rate, width and decay were modeled per burst, and coupling width per coupled unit, with log-normal mixed models and a random intercept for CO. Genotype was the fixed effect. As a robustness check, each measure was averaged per CO and compared with a linear model.

#### Immunohistochemistry

Puncta densities (synaptophysin, PSD-95 and colocalized puncta, and VGAT puncta per MAP2 surface area), GABA-A receptor α2 volume overlap with MAP2, and the neuronal composition ratios (proportions of NeuN+/DAPI, SATB2+/NeuN+ and CTIP2+/NeuN+) were averaged per CO. They were analyzed with linear mixed models (Kenward-Roger degrees of freedom) with genotype and cell line as fixed effects and differentiation as a random intercept.

Statistical details for each comparison are provided in the figure legends and **Supplemental Table 2.**

## Acknowledgments

The authors thank Dr. Yuriy Alekseyev and the members of the Boston University Chobanian & Avedisian School of Medicine Microarray and Sequencing Resource Core for their help and guidance with the sequencing experiments. We are thankful to Dr. Omer Revah, from the Hebrew University of Jerusalem for his guidance in the establishment of the calcium imaging experiments and to Dr. Mary Kate Joyce, from the Boston University Chobanian & Avedisian School of Medicine for helpful discussions. We want to thank Drs. Celine Vuong and Luis de la Torre-Ubieta, from the University of California, Los Angeles, for sharing data used in their original publication (*6*) as well as the discussion of this data. We also thank Nythia Vuppalapati for her last-minute imaging help. We are grateful to NIH agencies for their support: NIH/NIA RF1AG088529 (MPI: E. Zeldich and M. Thunemann), NIH/NIA R01AG093434 (MPIs: E Zeldich and J. TCW).

## Declaration of generative AI

During the preparation of this work, the authors used Claude (Opus 5; Anthropic, San Francisco, CA, USA) to assist with generation of portions of the analysis code. All AI-assisted code was reviewed, tested, and verified by the authors, who take full responsibility for the content and integrity of the work.

## Author contributions

EKK designed and performed all aspects of the cell culture experiments and interpreted the results. MS designed and performed bioinformatics and statistical analyses for scRNA-seq and human datasets. JL collected MEA data. PB and MW developed pipeline and analyzed MEA data. CVC and EKK developed the pipeline for the calcium imaging analysis. EKK and MS wrote the first drafts of the manuscript. NBC, MK, and CC helped with cell-culture maintenance. SE, MK, JZ, SG, CC, and MK performed quantitative analysis of immunohistochemical staining and image acquisition. MT, MM, CVC, CC, and EZ provided guidance, helped interpret the results, and edited the manuscript. EZ conceived the idea, oversaw the project, and secured funding.

## Resource availability

Raw and processed scRNA-seq data generated in this study have been deposited in the NCBI Gene Expression Omnibus database (GEO). All other data and scripts are available upon request.

