## Supplemental Figure and legends for "Expanded Inhibitory Signaling Shapes Neuronal Activity in a Human Cortical Organoid Model of Down Syndrome"

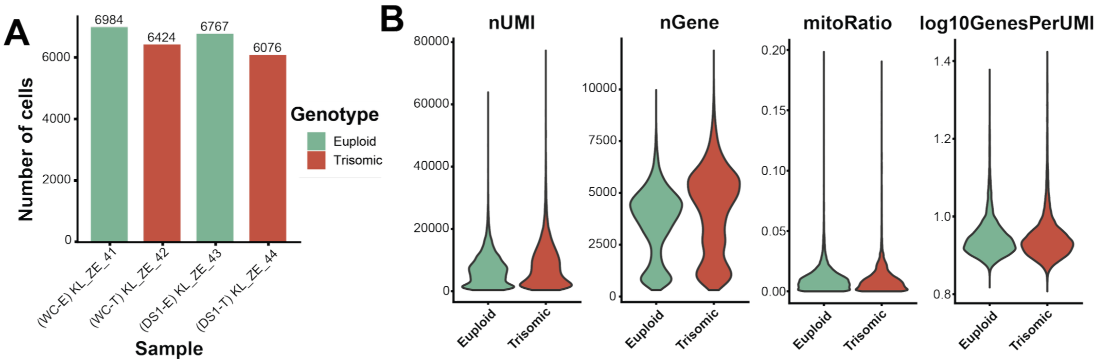



**Figure S1. Quality Control and Validation of scRNA-seq in COs. (A)** Number of cells per sample, colored by genotype (green, euploid; red, trisomic). **(B)** Number of UMIs, number of genes, mitochondrial ratio and log10(genes per UMI) per cell, split by genotype.

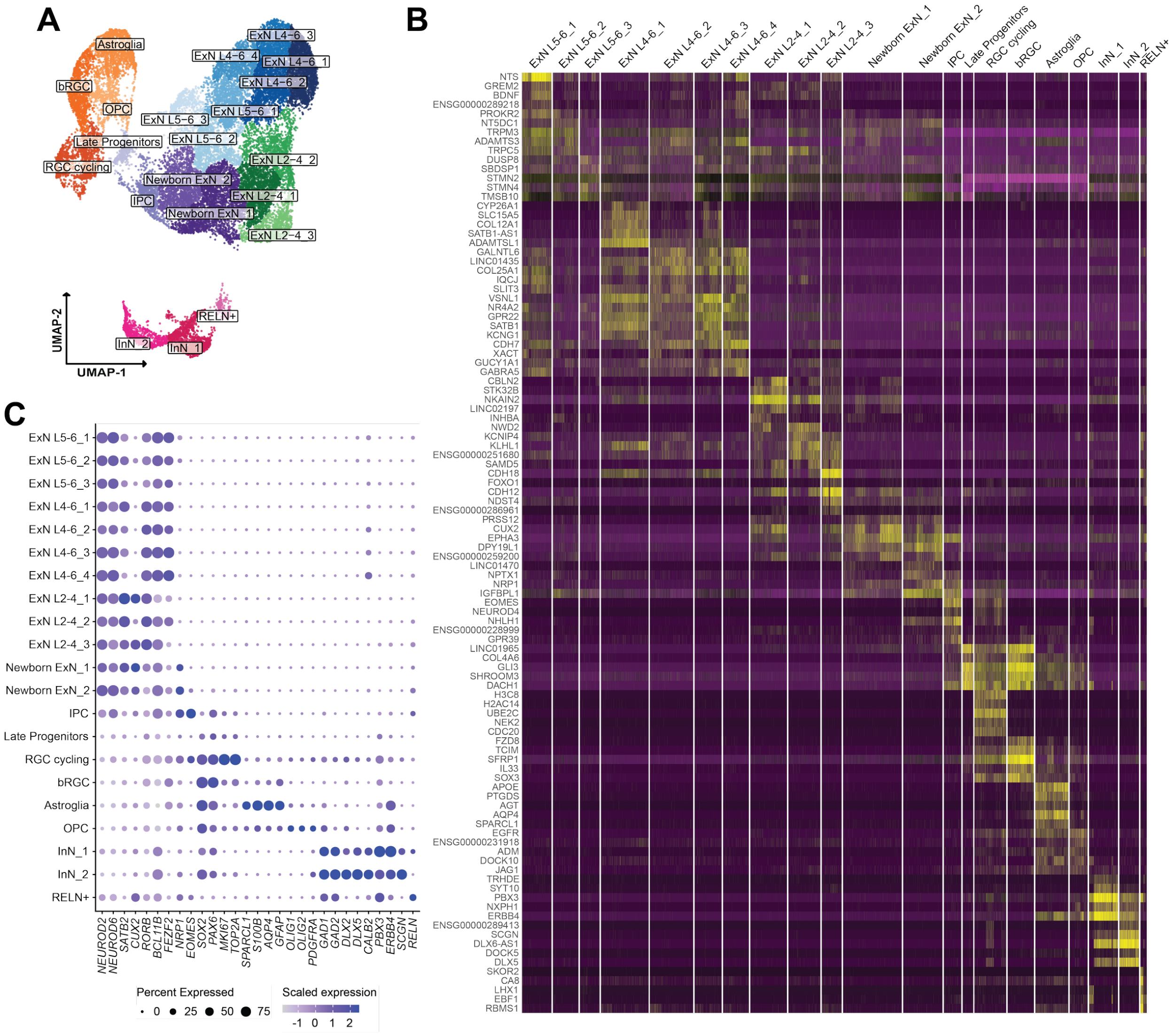


**Figure S2. Cellular heterogeneity in COs** (**A**) UMAP of 26,251 single cells from euploid and trisomic COs, colored by cluster at 0.22 resolution (21 clusters total). **(B)** Heatmap of the top 5 marker genes for each cluster at 0.22 resolution. Color denotes scaled expression. **(C)** Canonical markers for each major cell type. Dot size denotes the percentage of cells in a cluster expressing each gene, and color denotes scaled mean expression. Subclusters of ExN L2-4, ExN L4-6 and ExN L5-6 were merged for subsequent analyses.

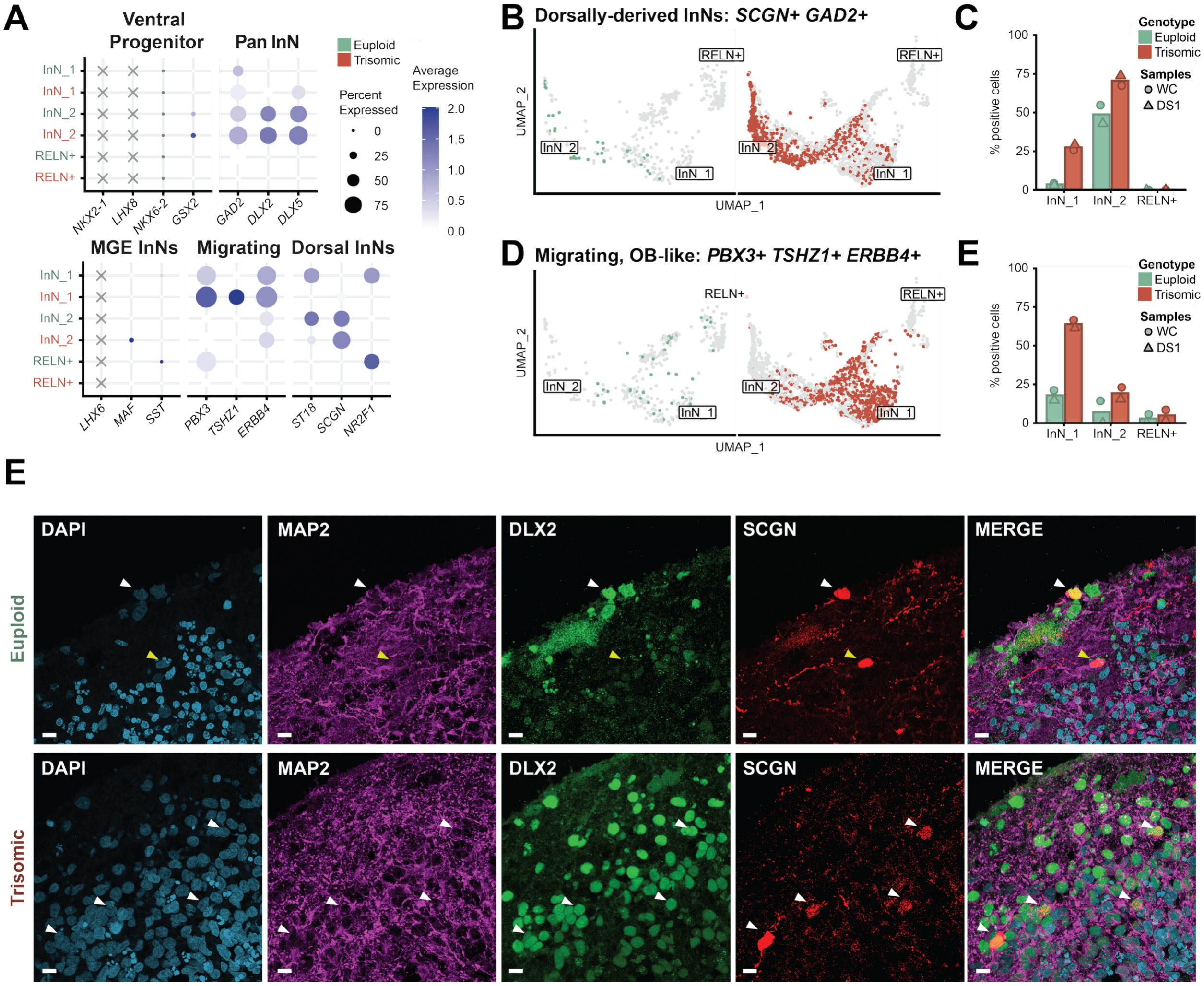



**Figure S3. Identity of inhibitory neuron (InN) populations in COs. (A)** Expression of markers distinguishing locally born dorsal and ventrally derived interneurons in identified interneuron clusters (InN_1, InN2, and RELN+), split by genotype. Markers are grouped as ventral progenitors, pan-interneuron, medial ganglionic eminence (MGE)-derived, migrating/olfactory bulb (OB)-like, and dorsally derived interneurons (after Keefe et al., 2025). Dot size denotes the percentage of cells in a cluster expressing each gene, and color denotes mean expression. **(B)** UMAP of interneuron clusters split by genotype, with *SCGN* and *GAD2* co-expressing cells (putative dorsally derived, local interneurons) colored. **(C)** Percentage of *SCGN* and *GAD2* co-expressing cells in each interneuron cluster, split by euploid and trisomic, shape denotes cell line (circle, WC; triangle, DS1). **(D)** UMAP of interneuron clusters split by genotype, with *PBX3*, *TSHZ1*, and *ERBB4* co-expressing cells (putative dorsally derived, migrating OB-like neurons) colored. **(E)** Percentage of *PBX3*, *TSHZ1*, and *ERBB4* co-expressing cells in each interneuron cluster, displayed as in (**C**). **(F)** Representative immunofluorescence images of euploid and trisomic COs at 120 DIV, stained for DAPI (nuclear marker), MAP2 (somatodentritic neuronal marker), DLX2 (InN lineage marker), and SCGN (locally derived dorsal InN marker).

Colocalization of DLX2+ and SCGN+ neurons indicated by white arrows, and non-colocalized SCGN+ cell indicated by yellow arrow. Scale bars: 10 µm.

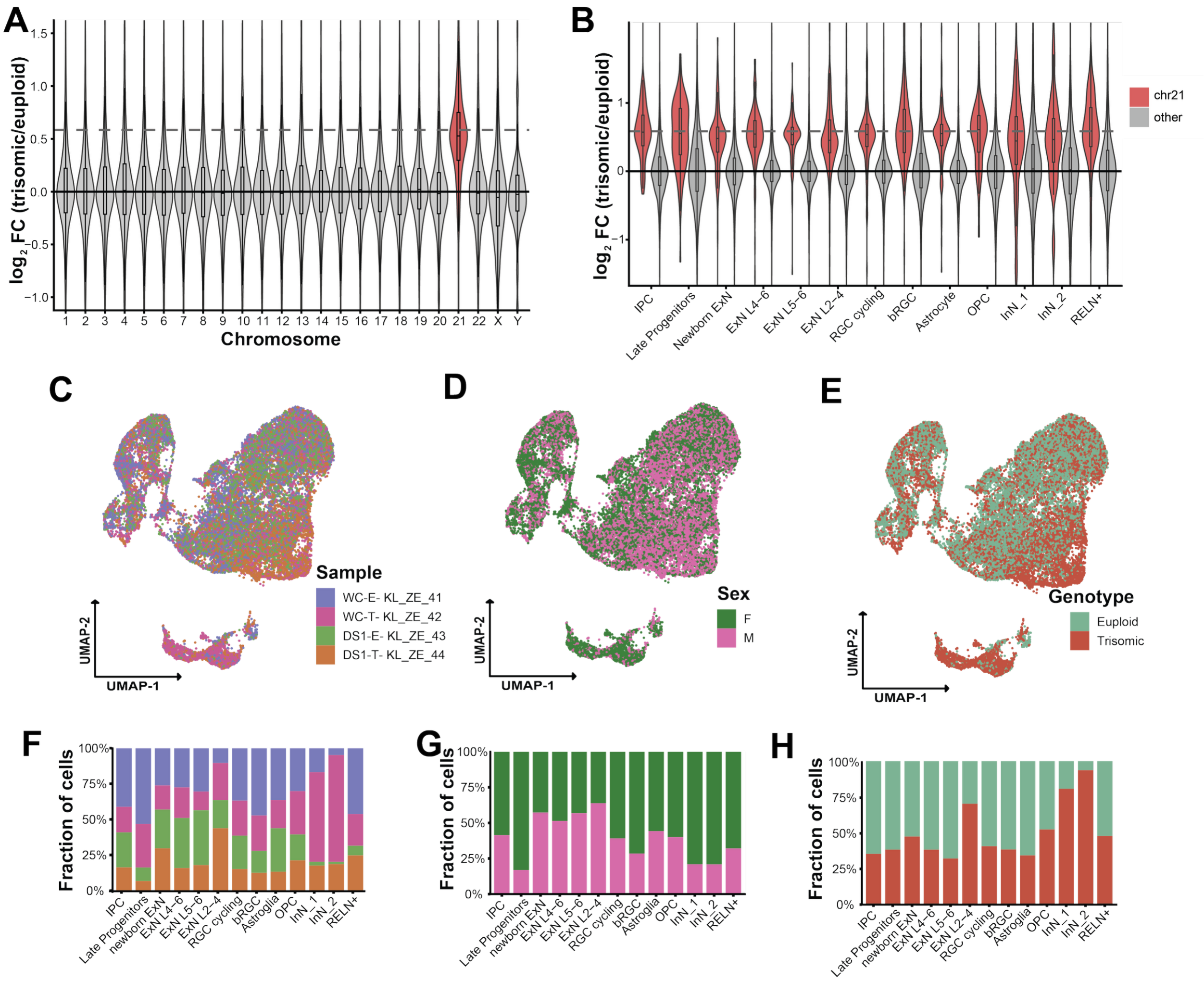



**Figure S4. Trisomy 21 validation and cluster characterization.** **(A)** Log2 fold change in gene expression (trisomic/euploid) for genes on each chromosome. **(B)** Log2 fold change of chr21 genes (red) and all other genes (gray) in each cell cluster. Dashed line denotes the 1.5-fold increase expected from trisomy (log2FC = 0.58). **(C–E)** UMAP colored by **(C)** sample, **(D)**, sex and **(E)** genotype. **(F–H)** Fraction of cells in each merged cluster contributed by **(F)** sample, **(G)** sex and **(H)** genotype.

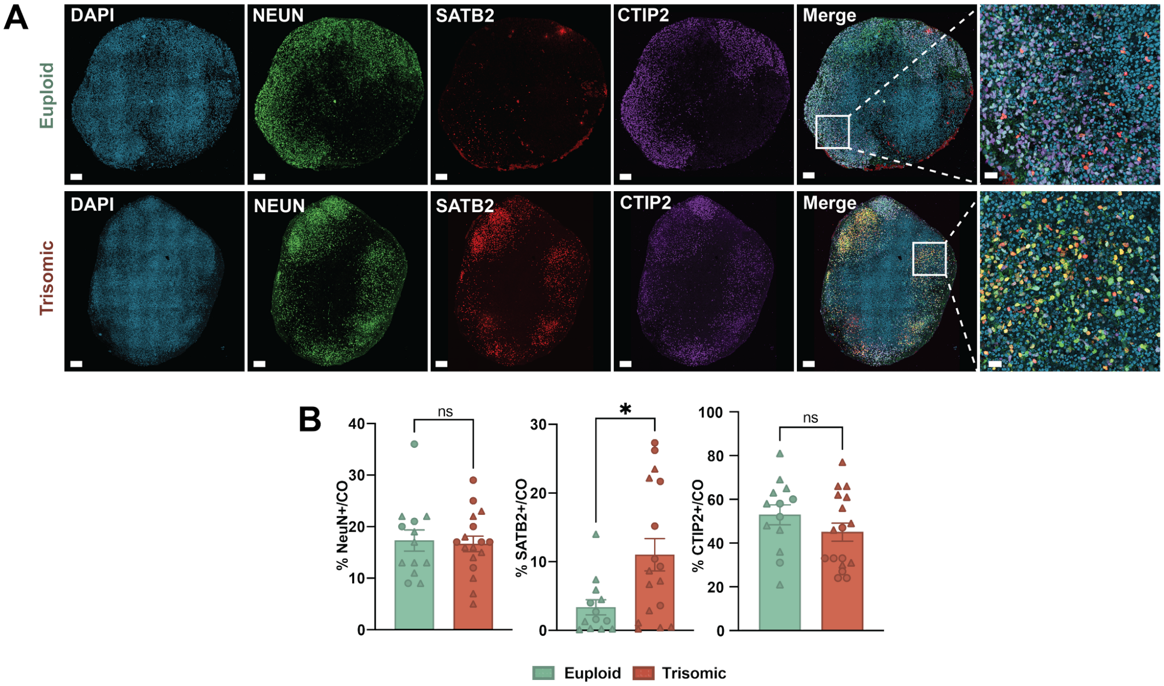


**Figure S5. Immunofluorescence validation of superficial- and deep-layer neurons. (A)** Representative immunofluorescence images of euploid and trisomic COs at 120 DIV, stained for NeuN (neurons), SATB2 (superficial layer neurons), CTIP2 (deep layer neurons) and co-stained with DAPI. Insets show magnified regions. Scale bars: 100 µm (20 µm magnified merge). **(B)** Percent NeuN+ (left) (LMM, difference= -0.73%, $p = 0.6919$), SATB2+ (middle) (LMM, difference = 7.11%, $p = 0.0174$) and CTIP2+ (right) (LMM, difference = -6.30%, $p = 0.2757$) cells per CO. Immunostaining data are from two cell lines: WC (3 differentiations) and DS1 (3 differentiations). Each point represents one CO ($n = 13$ euploid and 17 trisomic COs); shapes denote cell line. Bars show mean ± SEM; *$p < 0.05$; ns, not significant. Full statistics in **Supplementary Table 2.**

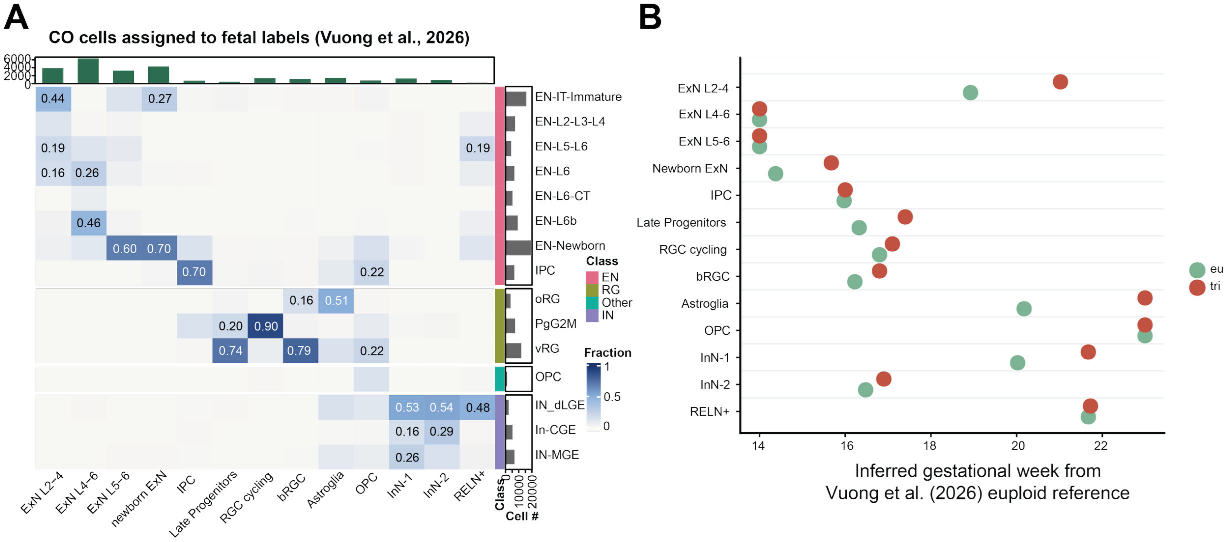



**Figure S6. Alignment of COs to the fetal cortex and inferred gestational age. (A)** Fraction of cells in each CO cluster (columns) assigned to each fetal cell type (rows; Vuong et al., 2026) by label transfer. Top, number of cells per CO cluster; right, number of cells per fetal cell type. Fetal cell types are grouped into excitatory neurons (EN), radial glia (RG), inhibitory neurons (IN) and other (OPC). **(B)** Inferred gestational week of each CO cluster, defined as the week of peak correlation with its matched euploid fetal cell type. Points show the mean of two COs per genotype. Reference range is 14 and 23 GW.

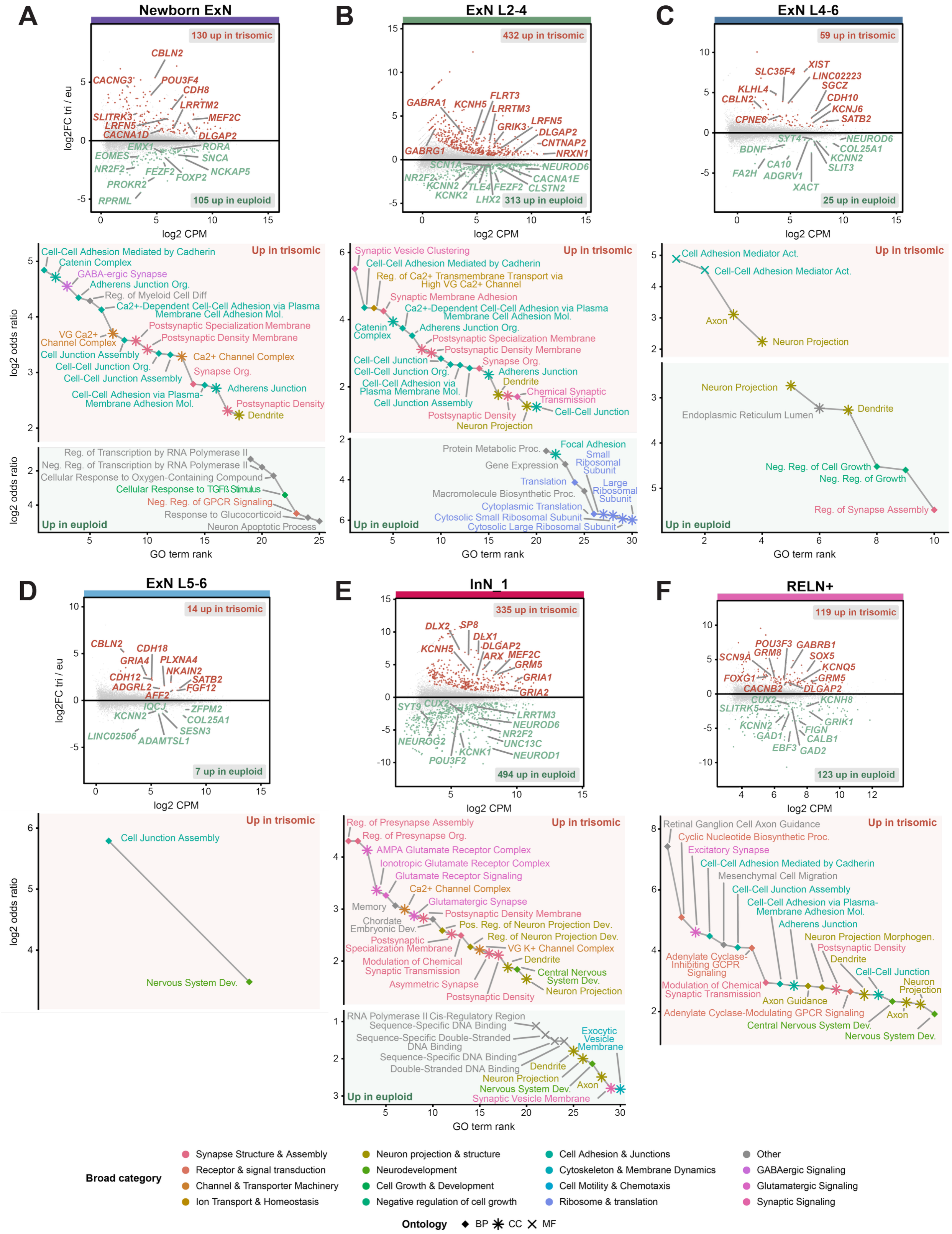


**Figure S7. Differential Expression and GO Enrichment in Neuronal CO Populations. (A-F)**

Differentially expressed genes (DEG) and enriched gene ontology (GO) terms in **(A)** newborn ExN, **(B)** ExN L2-4, **(C)** ExN L4-6, **(D)** ExN L5-6, **(E)** RELN+ neurons and **(F)** InN_1. Top, MA plots of log2 fold change (trisomic/euploid) against mean expression (log2 CPM). Red and green points denote genes significantly upregulated in trisomic and euploid COs, respectively (FDR < 0.05); gray points are not significant. DEGs with lowest FDR and relevant synaptic, ion channel, and cell identity genes are labeled. Bottom, GO terms (Enrichr GO Biological Process, Cellular Component and Molecular Function 2025) enriched among genes upregulated in trisomic (red shading) or euploid (green shading) cells. Each panel shows up to 20 trisomic and 10 euploid terms with FDR < 0.05, ordered by log2 odds ratio. Point color shows broad functional category, and shape shows the ontology (diamond, BP; star, CC; cross, MF). Non-neural terms were excluded.

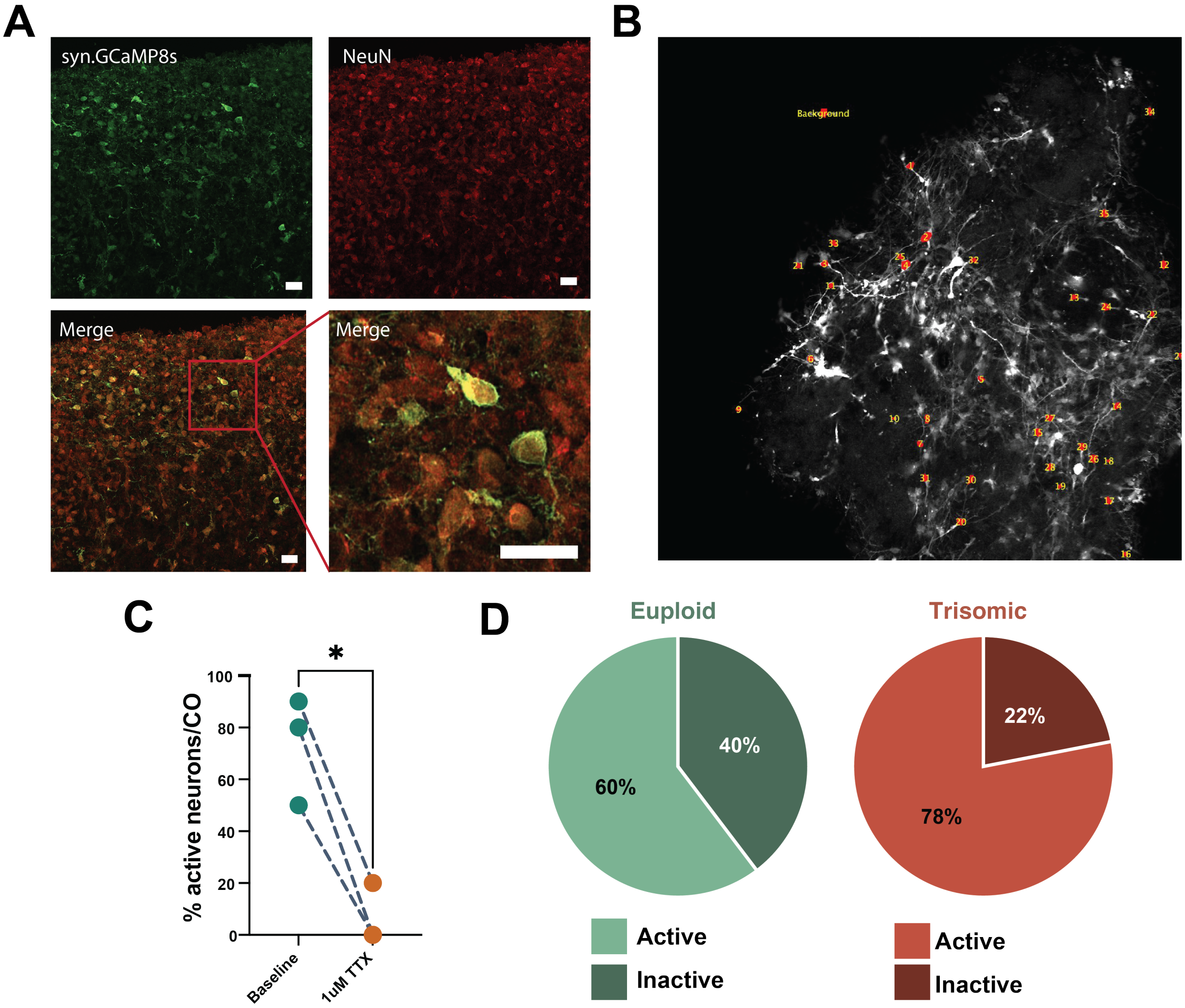


**Figure S8. Validation of GcaMP8s calcium imaging approach and CO activity profiling.** (**A**) Representative immunofluorescence images of GCaMP+ CO at 120 DIV stained for NeuN (Red; neuronal nuclei) to verify syn.GCaMP expression specificity. Scale bars: 20 µm (4 µm in magnified merge panel). (**B**) Representative maximum intensity projection (MIP) of region of interest (ROI) selection from the same FOV as **Fig. 3A**. (**C**) Comparison of the percentage of active neurons at baseline and after 1 µM Tetrodotoxin (TTX) treatment in COs. Paired t test ($*p < 0.05$, $n = 3$, BU3 cell line). (**D**) Pie charts showing the proportion of active and inactive neurons pooled across all euploid and trisomic COs ($n = 3,220$ euploid, $n = 3,430$ trisomic).

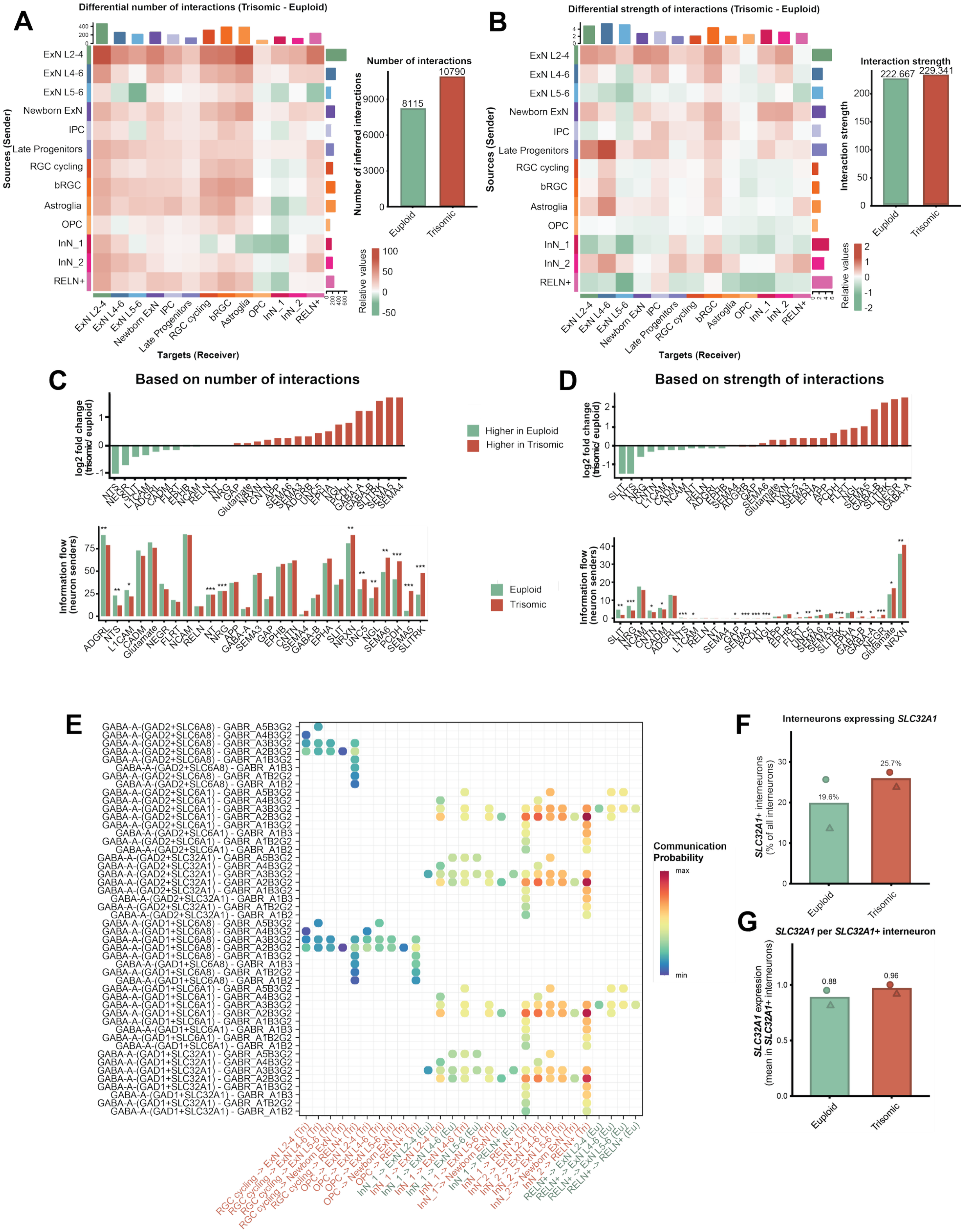


**Figure S9. Inferred cell-cell communication and GABAergic signaling across all cell types.**

**(A)** Left, differential number of inferred interactions between all cell types in trisomic relative to euploid cells. Rows denote sending (source) populations and columns receiving (target) populations; red, more interactions in trisomic COs; green, more interactions in euploid COs. Top and right bars show the total change (sum of absolute differences) in incoming and outgoing interactions for each cell type. Right, total number of inferred interactions across all cell types, split by genotype (green, euploid; red, trisomic) **(B)** As in (A), for interaction strength (arbitrary units, calculated probability of all significant ligand-receptor interactions). **(C)** Number of neuron-related signaling pathways among all cell types. Top, log2 fold change (trisomic/euploid) in the number of inferred interactions for each pathway; green, higher in euploid COs; red, higher in trisomic COs. Bottom, total signaling strength of each pathway in euploid and trisomic COs (paired Wilcoxon test, CellChat; $*p < 0.05$, $**p < 0.01$, $***p < 0.001$). **(D)** As in (**C**), for differential interaction strength. **(E)** GABA-A ligand-receptor pairs contributing to GABA-A interactions in euploid and trisomic COs. Each row is a ligand-receptor pair, with GABA ligand represented by a synthesis enzyme (*GAD1* or *GAD2*) and a transporter (*SLC32A1*, *SLC6A1*, or *SLC6A8*), and the receptor by its subunit combination. Only significant interactions are shown (permutation test, $p<0.05$). **(F)** Percentage of interneurons (InN_1, InN_2, RELN+) expressing *SLC32A1* (VGAT). Bars show the mean across samples; points show individual samples ($n = 2$ per genotype), shape denotes line (WC = circle, DS1 = triangle). **(G)** Mean *SLC32A1* expression in interneurons with *SLC32A1* expression > 0.

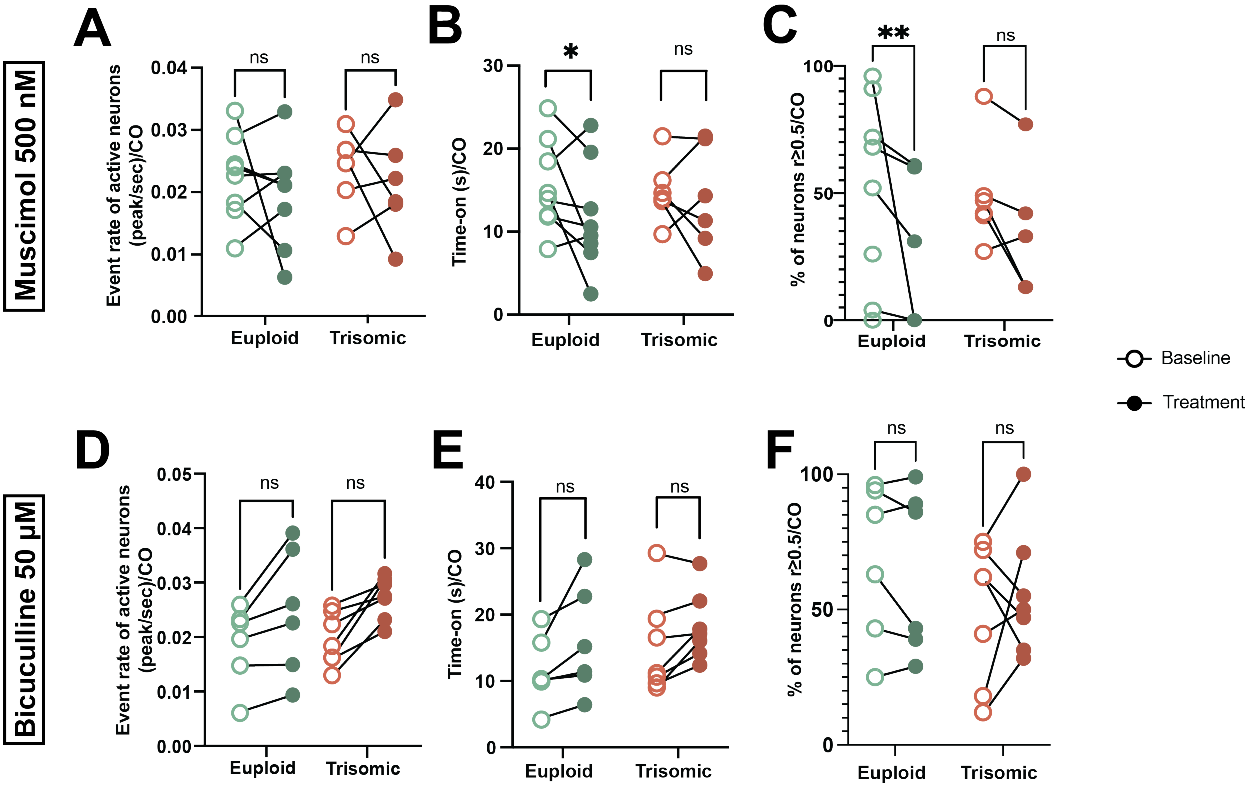


**Figure S10. Bicuculine and muscimol effects on functional metrics in euploid and trisomic COs.** (**A**) Spontaneous calcium activity was recorded in euploid and trisomic COs at baseline (open circles) and after 5 minute incubation with treatment (filled circles) with the GABA-A receptor agonist muscimol (500 nM; **A–C**) or the antagonist bicuculline (50 µM; **D–F**). Each point represents one CO, and lines connect baseline and treatment recordings from the same CO. Muscimol: n = 8 euploid and 6 trisomic COs. Bicuculline: n = 6 euploid and 7 trisomic COs (one cell line, 130 ± 10 DIV). (**A, D**) Event rate of active neurons (peaks/s). Muscimol did not change the event rate of active neurons (drug: $\chi^2(1) = 0.41$, $p = 0.52$; genotype × drug: $\chi^2(1) = 0.05$, $p = 0.83$). Bicuculline increased it overall (drug: $\chi^2(1) = 11.0$, $p = 9.0 \times 10^{-4}$) by a similar amount in both genotypes (euploid RR = 1.52, $p = 0.088$; trisomic RR = 1.57, $p = 0.065$; genotype x drug: $\chi^2(1) = 0.02$, $p = 0.90$). (**B, E**) Time on per active neuron (s). Muscimol reduced time on (drug: $\chi^2(1) = 5.08$, $p = 0.024$), significantly in euploid (ratio = 0.72, $p = 0.044$) but not trisomic COs (ratio = 0.91, $p = 0.75$; genotype x drug: $\chi^2(1) = 1.49$, $p = 0.22$). Bicuculline increased time on (drug: $\chi^2(1) = 11.3$, $p = 7.6 \times 10^{-4}$) similarly in both genotypes (euploid ratio = 1.34, $p = 0.059$; trisomic ratio = 1.32, $p = 0.087$; genotype x drug: $\chi^2(1) = 0.01$, $p = 0.90$). (**C, F**) Percentage of neuron pairs with pairwise Pearson correlation $r \geq 0.5$. Muscimol reduced the fraction of correlated pairs (drug: $\chi^2(1) = 16.4$, $p = 5.2 \times 10^{-5}$), significantly in euploid (OR = 0.19, $p = 0.0036$) but not trisomic COs (OR = 0.50, $p = 0.21$; genotype x drug: $\chi^2(1) = 2.76$, $p = 0.097$). Bicuculline did not affect pairwise correlation (drug: $\chi^2(1) = 0.02$, $p = 0.88$; genotype x drug: $\chi^2(1) = 0.13$, $p = 0.72$). Drug, genotype and genotype x drug effects were tested with GLMMs. Event rate used a zero-truncated Poisson (muscimol) or negative binomial (bicuculline) model, time on used a Gamma (muscimol) or lognormal (bicuculline) model, and correlated pairs used a beta-binomial model. All models included random effects for CO and FOV. Fixed effects were assessed with Wald $\chi^2$ tests. Asterisks indicate Šidák-corrected baseline vs. treatment comparisons within each genotype. Because genotype x drug interactions were not significant for any measure shown here, differences in significance between genotypes should not be read as genotype-specific drug responses. *$p < 0.05$, **$p < 0.01$; ns, not significant. Full statistical results in **Supplementary Table 2.**
